# Dynamic coupling of epithelial stem cells and elastin networks shapes lung architecture

**DOI:** 10.64898/2026.12.23.776434

**Authors:** Shuyu Liu, Arvind Konkimalla, Jeremy Morowitz, Vinay Kumar Dubey, Kyoshiro Tsuge, Naoya Miyashita, Aleksandra Tata, Purushothama Rao Tata

## Abstract

Complex three-dimensional tissue architecture is shaped by cells, the extracellular matrix (ECM), and the organization of these components. Although interactions between stem cells and niche cells are well established, how stem cells interact with the ECM to shape tissue architecture remains poorly understood. Leveraging mammalian lung alveoli as a paradigm, we utilized live imaging to identify that alveolar type 2 (AT2) epithelial stem cells preferentially reside within elastin cages. This spatial arrangement is established postnatally, dynamically remodeled during regeneration, and injury-induced migrating AT2s remain associated with elastin fibers. Manipulating AT2 abundance, perturbation of actin or loss of ITGA9, and their dysregulation in aging and diseases, disrupts elastin organization, suggesting that balanced stem cell number and AT2 attachment are important for maintaining tissue architecture. Together, AT2s act as anchors for elastin networks, thereby shaping the lung alveolar architecture.

## Main Text

The three-dimensional (3D) architecture of tissues is essential for organ function and must be properly established during development, maintained throughout life, and remodeled during regeneration (*1*). Studies across model organisms have established critical roles for epithelial stem cells and their interactions with surrounding niche cells in tissue maintenance and repair (*1*, *2*). Yet epithelial stem cells occupy distinct spatial arrangements across organs. In the epidermis, stem cells reside along a relatively flat basement membrane, whereas intestinal stem cells are confined to discrete crypts (*3*). In contrast, lung alveolar stem cells are sparsely distributed within 3D air sacs supported by intricate extracellular matrix (ECM) networks (*4*). How stem cells interact with the ECM to establish and maintain these diverse tissue architectures remain poorly understood.

During tissue renewal and repair, epithelial stem cells and their progeny undergo coordinated proliferation, migration, and differentiation. However, their spatial dynamics differ markedly across organs. In the intestine, stem cell progeny migrates from crypts toward villi in a conveyor belt-like manner, while stem cells remain largely confined to their crypt niches (*5*, *6*). In the skin, epithelial cells migrate collectively as sheets to close wounds (*7*). In contrast, alveolar stem cells can migrate between neighboring alveolar sacs to replenish damaged regions (*8*). Whether and how stem cell–ECM associations are maintained or reorganized during these distinct modes of tissue regeneration remains an open question (*1*, *9*, *10*).

The lung alveolus provides a model for investigating these relationships within a complex three-dimensional environment. Its epithelium comprises flattened alveolar type 1 cells (AT1s) and sparsely distributed cuboidal alveolar type 2 cells (AT2s), which serve as resident stem cells (*11*, *12*). Aging and diverse lung diseases, including bronchopulmonary dysplasia (BPD), chronic obstructive pulmonary disease (COPD), idiopathic pulmonary fibrosis (IPF), and lung cancer, are associated with altered alveolar architecture and changes in AT2 cell abundance or state, ranging from age-associated AT2 depletion to expansion of AT2-derived malignant cells (*13*, *14*). These observations suggest a potential relationship between AT2s and the ECM organization. The underlying ECM contains various matrix proteins including interconnected and entangled elastin fibers that provide structural integrity and elastic recoil (*15*). During injury repair, normally quiescent AT2s become activated to proliferate, migrate, and differentiate, while the surrounding ECM undergoes remodeling (*8*, *11*, *12*, *16*, *17*). How AT2s spatially associate with elastin fibers during these dynamic processes, and whether these associations are restored or reorganized during regeneration, remains unknown (*17*).

Here, using 3D whole-mount imaging, we identify a stereotyped spatial arrangement in which AT2s preferentially localize at elastin fiber intersections that form cage-like structures, and establish how this pattern emerges during postnatal development. Combining mouse injury models, transcriptional analyses, confocal microscopy, and live imaging, we show that AT2s remain associated with elastin fibers throughout injury and repair, with migrating AT2s following trajectories aligned with these fibers. Analyses across models of altered AT2 cell abundance reveal that both depletion and expansion disrupt elastin network organization. Furthermore, AT2-specific perturbations of actin- or ITGA9-mediated cell attachment implicate stem cell anchoring in maintaining elastin network architecture. Together with analyses of aged and diseased lungs, our findings reveal a close structural and dynamic relationship between epithelial stem cells and ECM networks, suggesting a broader role for stem cells in maintaining tissue architecture.

### AT2s preferentially occupy elastin cages established during postnatal alveolar development

To determine how AT2s are positioned relative to the alveolar ECM, we performed 3D whole-mount imaging of adult mouse accessory lobes stained for major ECM proteins (Fig. 1A). COL4A1, LAMA1, and FN1 formed a continuous sheet beneath the alveolar epithelium (Fig. 1B). As expected, fluorescent hydrazide labeling revealed a fishnet-like network of cross-linked elastin fibers in the alveolar parenchyma (Fig. 1C, fig. S1A, and Video S1), with sheath-like structures around airways, lymphatics, and vessels (fig. S1A). Interestingly, we identified two distinct patterns of association between AT2s and elastin fibers. In one, individual AT2s were enclosed by bundled fibers, forming cage-like structures (AT2:cage), whereas in the other, AT2s associated with loosely arranged fibers (AT2:fibers) (Fig. 1C, and fig. S1B, Video S1). Although both patterns occurred throughout the parenchyma, quantification revealed that most AT2s preferentially occupied elastin cages at homeostasis (Fig. 1D).

**Fig. 1.**
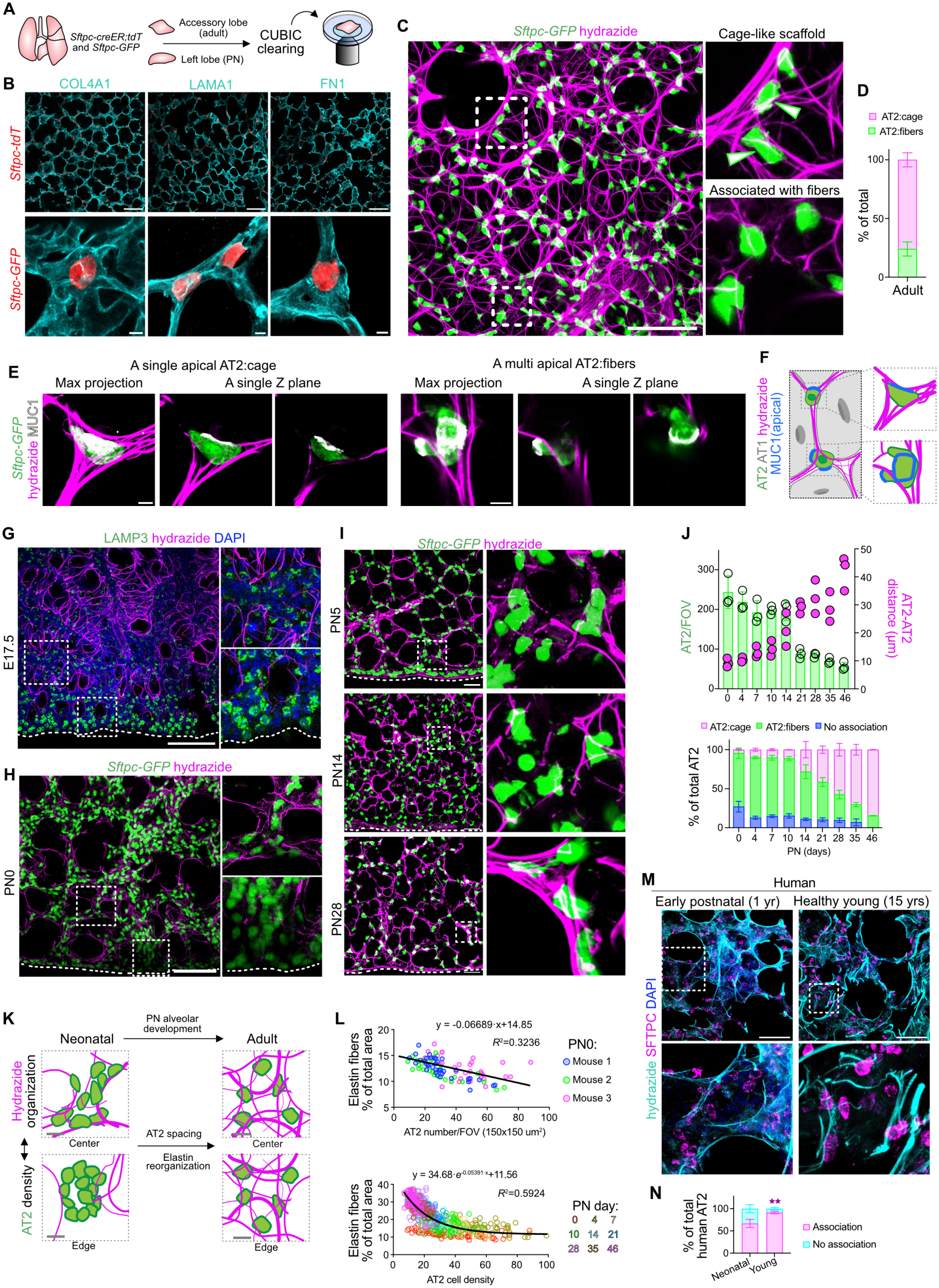
AT2s and elastin fibers form a stereotyped spatial pattern during postnatal alveolar development. **A.** Schematic of the wholemount confocal imaging pipeline. Adult accessory lobes and postnatal left lobes were collected from tamoxifen induced *Sftpc-creER;R26R-LSL-tdT* and *Sftpc-GFP* mice follow by hydrazide staining, CUBIC clearing and 3D imaged. **B.** Immunostaining for COL4A1, LAMA1 and FN1 in adult homeostatic *Sftpc-creER;R26R-LSL-tdT* and *Sftpc-GFP* lungs. Max projections: 20μm. 100μm scale bars for *Sftpc-creER;R26R-LSL-tdT* lungs and 5μm for *Sftpc-GFP* lungs. **C.** A 3D view of the homeostatic elastin fishnet-like architecture showing AT2s and the associated elastin fibers. AT2s are localized in a cage-like scaffold of elastin fibers (white arrow heads, AT2:cage) or associated with elastin fibers that do not organize into a 3D scaffold (AT2:fibers). Max projection: 70μm. Scale bar: 100μm. **D.** Quantification of the percentage (%) of AT2s showing the AT2:cage or AT2:fiber pattern. N = 3 mice and n = 1196 AT2s. **E.** 3D views of AT2s showing their apical domains (MUC1) and association with elastin fibers. Max projections: 10μm. Scale bars: 5μm. **F.** Schematic illustrating that AT2 cell localization and elastin fiber organization. **G.** Immunostaining for LAMP3 and hydrazide in an embryonic day 17.5 (E17.5) lung showing a proximal-to-distal gradient of the elastin organization. At the edge of the lung, there is no elastin fiber. Max projection: 10μm. Scale bar: 100μm. **H.** Hydrazide staining showing the elastin architecture and AT2-elastin fiber organization in a postnatal day 0 (PN0) lung. Max projection: 20μm. Scale bar: 100μm. **I.** Time-evolving spatial pattern of AT2s and elastin fibers on the edge of the left lung lobe during postnatal development. Max projections: 20μm. Scale bar: 100μm. **J.** Quantification of AT2 cell number in a given area (424.26×424.26 μm^2^), the distance between two AT2s, and % of AT2s showing the AT2:cage pattern, AT2:fiber pattern or no association with elastin fibers. N = 3 mice. **K.** Schematic illustrating the regional difference and heterogeneity of AT2-elastin organization patterns in the neonatal lung and elastin reorganization during PN development to establish AT2-elastin patterns in the adult lung. **L.** Scattered plots and regression analyses for % elastin fiber coverage/area and AT2 cell density (AT2 cell number/150×150 μm^2^ area). A linear regression (*R^2^* = 0.3236) characterizes the correlation in PN0 lungs. An exponential decay model (*R^2^* = 0.5924) fits the data across PN day 0 to day 46. **M.** Immunostaining for SFTPC and hydrazide in an early postnatal human lung (1 year old) and a healthy young human lung (15 years old) showing the spatial association of human AT2s and elastin fibers. Max projections: 20μm. Scale bars: 100μm. **N.** Quantification of % human AT2s showing association with elastin fibers. Two-tailed unpaired t-test with Welch’s correction. \*\**P* = 0.0028. N = 5 individuals for each condition and n = 3060 AT2s for human infant lungs (7 months to 1 year), n = 1556 AT2s for healthy young human lungs (15-22 years). AT2s for human infant lungs (7 months to 1 year), n = 1556 AT2s for healthy young human lungs (15-22 years).

To further characterize this arrangement, we co-stained elastin fibers with MUC1, an apical membrane marker. We found that elastin fibers surrounded the basolateral AT2 surface, independent of the number and distribution of apical domains (Fig. 1, E and F). Immunostaining detected both assembled fibers and non-assembled, uncross-linked elastin (fig. S1C), but no elastin signal within AT2s. Consistently, single-cell RNA-seq datasets, including ours (fig. S1D), showed *Eln* expression in fibroblasts but not epithelial cells. However, AT2s expressed CTSA, NEU1 and GLB1, components of the elastin receptor complex, which is critical for assembling and maintaining the elastin network (*18*) (fig. S1, E and F). These results indicate that AT2s associate with, rather than produce, elastin fibers.

We next sought to determine when the stereotyped AT2-elastin spatial arrangement emerges during development. Similar to adult tissues, *Eln* transcripts are highly enriched in *Acta2*^+^ fibroblasts, but not in AT2s (fig. S2A). At the pseudoglandular stage, elastin was restricted to regions surrounding the proximal epithelium (fig. S2B). Elastin fibers are almost absent in the distal tip regions, but they appeared with the emergence of AT2s as development progresses (Fig. 1G, and fig S2, C and D). Because elastin deposition varied along the proximal–distal axis, we standardized imaging relative to the lung edge. By E17.5, elastin fibers were evident along the basolateral surface of AT2s in interior regions but remained absent at the peripheral edge (fig. S2C). By E19.5, nascent elastin scaffolds surrounded AT2s (fig. S2D).

At postnatal day 0 (PN0), COL4A1, LAMA1 and FN1 already formed a continuous sheet similar to that in adult lungs (fig. S2E). In contrast, elastin underwent extensive remodeling during postnatal alveolar development (*19–21*). At PN0, most AT2s were associated with elastin fibers throughout the distal lung, except at the outermost edge (Fig. 1H, and fig. S2, F and G). As alveoli matured, AT2 density decreased and the distance between neighboring AT2s increased. These changes accompanied the emergence of an organized fishnet-like elastin network and the characteristic AT2:cage and AT2:fibers patterns (Fig. 1, I and J, and fig. S2, G and H). Notably, peripheral regions retained higher AT2 density and poorly organized elastin fibers, whereas deeper parenchymal regions showed lower AT2 density and a more defined network (Fig. 1K, and fig. S2I). We therefore asked whether AT2 density correlates with elastin organization. Quantification at PN0 (Fig. 1L, upper panel) and across postnatal stages revealed that AT2 cell density inversely correlates with elastin fiber organization, following an exponential decay relationship (*R*² = 0.5924) (Fig. 1L, lower panel).

Finally, to determine whether a similar association occurs in human lungs, we examined samples from infants (7–12 months) and young adults (15–22 years) (Fig. 1M, and fig. S2J). We found that some of the AT2s in infant lungs were associated with elastin fibers, and this proportion increased significantly in young adults (Fig. 1N) (*22*). In contrast, COL4A1 formed a continuous sheet without a stereotyped association with AT2s (fig. S2K). Together, these findings suggest that AT2-elastin spatial associations emerge during alveolar development and that this stereotyped association is conserved between mouse and human lungs.

### AT2-elastin spatial association is disrupted and is re-established during alveolar regeneration

During injury-repair, alveolar parenchyma undergoes extensive remodeling. Therefore, we sought to test whether the AT2:elastin association undergoes remodeling after injury. To follow these changes over time, we used the butylated hydroxytoluene (BHT) model, which damages AT1 and endothelial cells and induces alveolar ECM remodeling (*23–26*). We examined lungs during the acute response (days 0–3), tissue remodeling (days 6–15), and return toward homeostasis (days 21-30) (Fig. 2A) (*17*). Whole-mount imaging revealed disruption of the fishnet-like elastin network, accompanied by a decrease in the AT2:cage pattern and AT2 cell circularity. Similarly, we found that the AT2:cage pattern is disrupted following bleomycin-induced lung injury (fig. S3A). Interestingly, elongated AT2s remained associated with residual elastin fibers (Fig. 2, B and C, and fig. S3, B and C). Quantification of alveolar lumen area, AT2 abundance, and elastin fiber organization identified days 15-21 as a transition from tissue remodeling toward recovery (fig. S3C). In contrast, COL4A1 and FN1 showed less pronounced changes (fig. S3, D and E), suggesting that elastin networks undergo particularly extensive reorganization after injury.

**Fig. 2.**
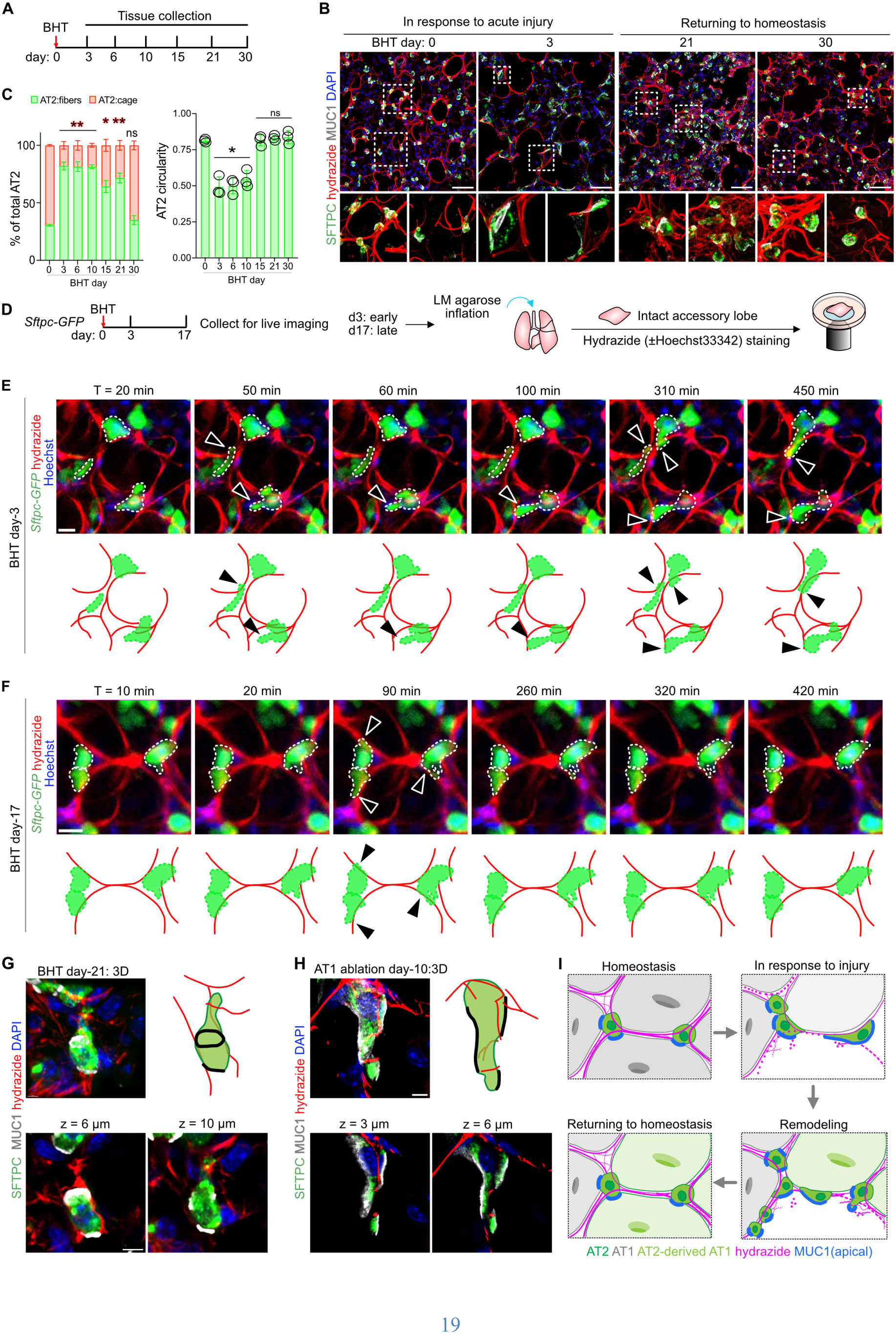
During injury-induced lung repair, the spatial pattern of AT2s and elastin fibers is disrupted and reestablished. **A.** Experimental schematic of BHT injury and lung collection. **B.** Immunostaining for SFTPC, MUC1 (an apical marker), and hydrazide in BHT-injured lungs showing the dynamic change of tissue topology, AT2-elastin fiber organization patterns and AT2 cell shape. Max projections: 20μm. Scale bars: 50μm. **C.** Quantification of % AT2s showing the AT2:cage or AT2:fiber pattern over the course of BHT injury repair. One-way ANOVA with the Geisser-Greenhouse correction followed by Dunnett’s multiple comparison test comparing each time point to day 0. \**P* < 0.05, \*\**P* < 0.01, \*\*\**P* < 0.001. ns, not significant. N = 3 mice and n ≥ 300 AT2s per time point. **D.** Experimental schematic of live-imaging on BHT-injured *Sftpc-GFP* mice lungs and tissue collection at day-3 or 17 for LM agarose inflation, hydrazide staining and live-imaging. **E.** Live-imaging of BHT day-3 injured lung showing AT2s morphological change with extend projecting structures (black arrowheads) along elastin fibers for migration. Scale bar: 10μm. **F.** Live-imaging of BHT injured day-17 lung showing AT2s on elastin scaffolds and extend retractile projections (black arrowheads) towards neighboring elastin fibers. Scale bar: 10μm. **G and H.** Immunostaining for SFTPC, MUC1, and hydrazide in a day-21 BHT-injured lung (G) and a day-10 AT1-ablated lung (H), and schematics showing that the retractile projection is distinct from the apical membrane. **I.** Schematic illustrating the dynamic changes of the lung tissue topology, AT2-elastin fiber organization patterns, and AT2 cell shape after injury.

AT2s are known to migrate during alveolar repair (*8*, *16*), but their spatial relationship with ECM fibers during migration is unclear. To determine how AT2s maintain their associations with elastin during regeneration, we performed live imaging of hydrazide-stained, inflated accessory lobes from *Sftpc-GFP* mice (Fig. 2D). On day-3 after BHT injury, we observed elongated AT2s moving along residual elastin fibers while maintaining close contact with them (Fig. 2E, and fig. S4A, Video S2). Consistently, immunostaining of fixed lungs revealed that SPRR1A-positive migratory AT2s remained associated with elastin fibers (fig. S4B). Similarly, most KI67^+^ proliferating AT2s were found outside the cage-like structures but they remain attached to at least one elastin fiber (fig. S4, C and D). These observations suggest that AT2s undergo changes in their local elastin associations as they proliferate and migrate during repair.

We next asked how AT2-elastin contacts change as alveolar architecture returns toward homeostasis. Live imaging on day-17, during the transition toward recovery, revealed AT2s extending and retracting projections toward neighboring elastin fibers (Fig. 2F, fig. S4E, and Video S3). Co-staining for E-cadherin indicated that these projections originated from the basolateral rather than the apical cell surface (fig. S4F). Three-dimensional imaging at day-21 further revealed close AT2–elastin associations in recovering alveoli (Fig. 2G). To test whether similar behavior occurs following a different type of injury, we examined selective AT1 ablation in *Ager-creER;R26R-DTR* mice (fig. S5) (*17*). As alveolar organization recovered, AT2s again formed basolateral projections contacting nearby elastin fibers on day-10 (Fig. 2H). Thus, dynamic AT2–elastin contacts were observed across two independent injury models.

Together, these findings suggest that although injury disrupts the characteristic AT2:cage arrangement, AT2s remain associated with elastin fibers during migration and reestablish cage-like spatial relationships as the network remodels (Fig. 2I).

### Altered AT2 cell abundance disrupts elastin network organization

The persistence of AT2-elastin associations during regeneration raised the possibility that AT2s contribute to the organization of the alveolar fiber network. To test this, we selectively depleted AT2s using an established diphtheria toxin A ablation model (Fig. 3, A and B) (*12*, *27*). Whole-mount imaging revealed that AT2 depletion caused alveolar simplification and a marked disruption of the fishnet-like elastin network (Fig. 3C, and Video S4). Importantly, these changes occurred without overt fibrosis, detectable AT2 differentiation, or a significant increase in CD45^+^ immune cells (fig. S6, A to C). COL4A1 retained its continuous sheet-like organization despite changes in alveolar morphology (fig. S6B). These observations suggest that elastin disorganization is not simply a consequence of widespread ECM loss or immune cell accumulation. To distinguish changes in elastin fiber architecture from altered elastin production, we examined elastin protein and gene expression. Immunostaining confirmed changes in elastin fiber structure (fig. S6D), whereas *Eln* expression in alveolar fibroblasts was not significantly different after AT2 depletion (fig. S6E). Thus, the disrupted fiber network was not accompanied by a detectable decrease in fibroblast elastin transcription.

**Fig. 3.**
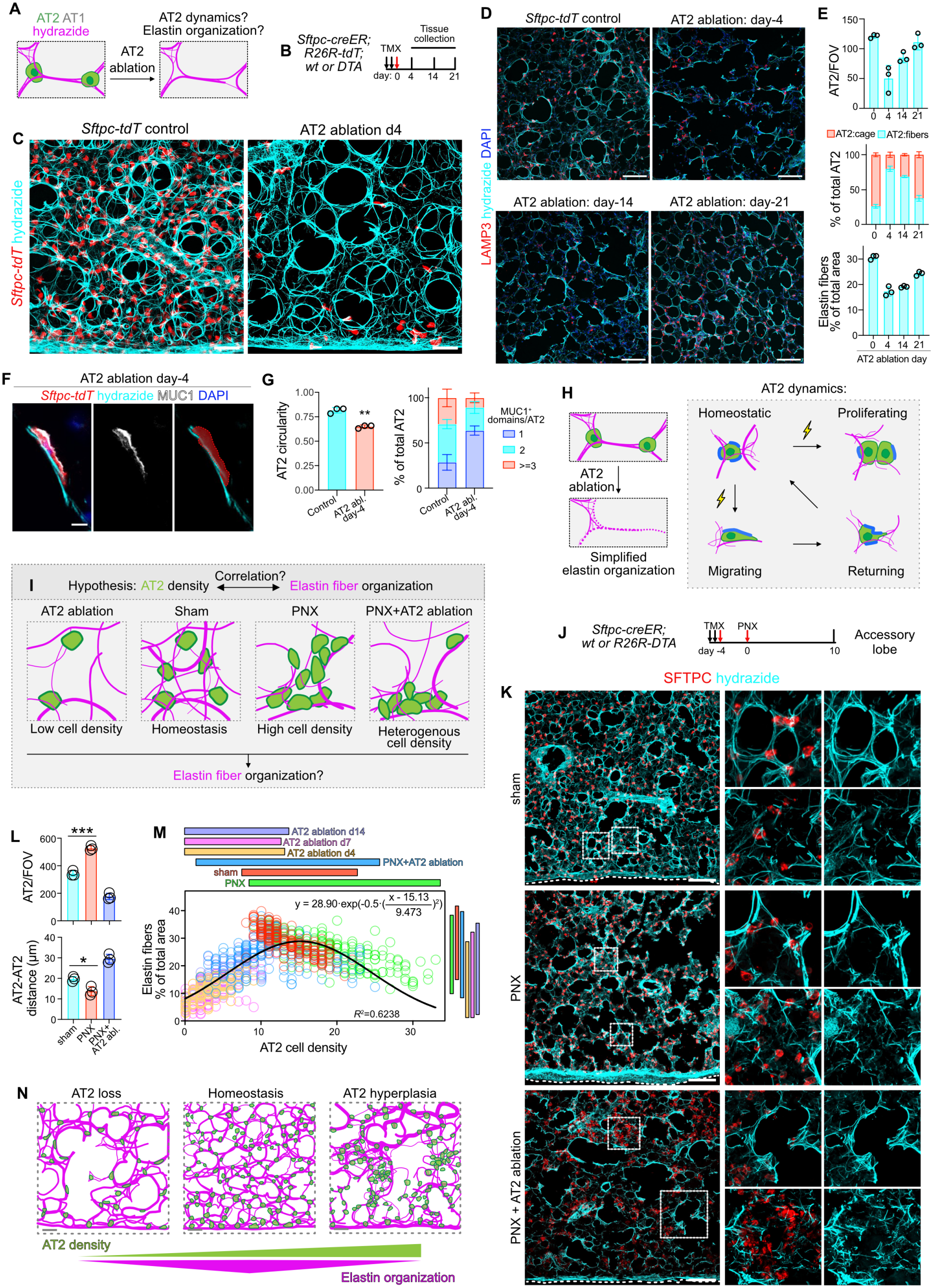
AT2 cell abundance is linked to elastin network organization. **A and B.** Schematic illustrating the experimental hypothesis (A) and experimental workflow (B) using the *Sftpc-creER;R26R-tdT;DTA* AT2 ablation model. **C.** Hydrazide staining showing the significant loss of AT2s and simplified elastin architecture after AT2 ablation. Max projections: 100μm. Scale bars: 50μm. **D.** Immunostaining for LAMP3 and hydrazide in AT2-ablated lungs showing the loss and recovery of the AT2 population and the fishnet-like elastin architecture. Max projections: 20μm. Scale bars: 100μm. **E.** Quantification of AT2 cell number in a given area (424.26×424.26 μm^2^), % AT2s showing the AT2:cage or AT2:fiber pattern, and % elastin fiber coverage/area. N = 3 mice per time point. **F.** MUC1 and hydrazide staining showing AT2 cell shape changes and association with elastin fiber on day-4 post AT2 ablation. Scale bar: 5μm. **G.** Quantification of AT2 circularity and % of AT2s with different numbers of MUC1^+^ domains. Statistical significance was determined using an unpaired Student’s *t* test with Welch’s correction. \*\**P* = 0.0023. N = 3 mice per condition. **H.** Schematic illustrating the dynamics of AT2s and elastin fibers in the AT2 ablation model. **I.** Schematic illustrating the hypothesis and experimental strategies to manipulate AT2 density. AT2 cell density is maintained at a homeostatic level, correlating to the fishnet-like elastin architecture, whereas both decrease and increase of the AT2 density led to elastin disorganization. **J.** Experimental design to manipulate AT2 density. *Sftpc-creER* mice (tamoxifen administered) received sham surgery or PNX at day-0. For combined PNX and AT2 ablation, *Sftpc-creER;R26R-DTA* mice received tamoxifen administration at days −6 to −4, and PNX surgery at day 0. For AT2 ablation, *Sftpc-creER;R26R-DTA* mice received tamoxifen administration at day −6 to −4. Lungs were collected at day-10, followed by tissue collection. **K.** Immunostaining for SFTPC and hydrazide showing AT2 density, the organization of elastin fibers and AT2-elastin fiber patterning. Max projections: 20μm. Scale bars: 100μm. **L.** Quantification of AT2 cell number in a given area (707.11×707.11 μm^2^) and the closest distance between two AT2s. Statistical significance between control and day-4 AT2-ablated lungs was determined using an unpaired Student’s *t* test with Welch’s correction. \*\*\**P* = 0.0003, \**P* = 0.0242. N = 3 mice per condition. **M.** Scattered plot and regression analysis for % elastin fiber coverage/area and AT2 density (AT2 cell number/150×150 μm^2^ area) across different AT2 density manipulation models. A Gaussian model (*R^2^*= 0.6238) fits the bell-shaped relationship between elastin fiber organization and AT2 density. **N.** Schematic illustrating that AT2 density correlates to the elastin organization. At homeostasis, AT2s exhibit modest density, and elastin fibers organize into a fishnet-like architecture. Either AT2 loss or AT2 hyperplasia causes elastin disorganization and altered tissue topology.

We next followed the temporal relationship between AT2 cell number and elastin organization in the AT2 ablation model. AT2 abundance initially decreased by 50.22 ± 12.63% and gradually recovered as the surviving AT2s proliferated (Fig. 3, D and E, and fig. S6F). Notably, elastin fiber coverage and the fraction of AT2s enclosed by elastin cages decreased after ablation but increased again as AT2s repopulated the alveoli (Fig. 3E). These findings suggest coordinated recovery of AT2 abundance and elastin network organization.

To characterize the behavior of surviving AT2s, we examined their morphology and transcriptional state. Following ablation, AT2s adopted elongated shapes and displayed altered MUC1^+^ apical domains (Fig. 3, F and G). Additionally, re-analysis of previously described transcriptome data from migratory AT2 state (*27*) showed decreased expression of adhesion-related genes (*Cdh1*, *Itgb1*) and increased expression of migration-associated genes (*Sprr1a*, *Ezr*) (fig. S6G). Interestingly, these elongated AT2s remained closely associated with elastin fibers along their basolateral surface (Fig. 3F, and fig. S6H), similar to the migratory cells observed after BHT injury.

We then performed live imaging at days 4 and 14 after AT2 depletion to assess cell-fiber dynamics during early and late repair. Surviving AT2s moved along elastin fibers at the early time point and extended projections toward neighboring fibers during recovery (fig. S6, I to L). These behaviors resembled those observed after BHT injury and AT1 ablation, suggesting that AT2s maintain dynamic contacts with elastin even as cell shape and network architecture change during regeneration (Fig. 3H). These findings together with data from postnatal development and AT2 ablation suggest that changes in AT2 density affect elastin organization. To test this hypothesis, we examined four different conditions with varying AT2 densities: sham control, pneumonectomy (PNX), AT2 ablation, and combined PNX-AT2 ablation. Of note, PNX-induced compensatory growth transiently increases AT2 density whereas PNX+AT2 ablation results in regional differences in cell density (Fig. 3, I and J). We focused on the accessory lobe in all conditions, where PNX-induced compensatory growth is prominent. Consistent with our hypothesis, staining for SFTPC and hydrazide revealed distinct AT2 densities in sham, PNX and PNX+AT2 ablation models with altered elastin organization in both directions (Fig. 3, K and L). In a direct comparison across these conditions, local AT2 density showed a non-linear relationship with elastin fiber organization (Fig. 3M). Intermediate AT2 densities were associated with relatively preserved elastin networks, whereas both reduced and increased AT2 abundance accompanied fiber disorganization, best described by a Gaussian fit (*R*² = 0.6238) (Fig. 3, M and N). To further evaluate AT2 density on elastin organization in the same lobe, we devised an AAV5-based strategy to regionalize AT2 ablation. Examination of two adjacent regions with or without AT2s showed clear demarcation of elastin organization (fig. S6, M to P). These data suggest that changes in AT2 cell numbers directly influence elastin network organization.

### AT2 cell attachment contributes to elastin network organization

The above findings suggest that AT2 cell abundance is associated with elastin organization, but do not establish whether AT2 cell attachment contributes to this relationship. To address this, we perturbed actin-dependent AT2 cell behavior by selectively deleting *Arpc3* or *Rac1* (Fig. 4, A and B). In both models, we found that AT2s change their localization, exited the elastin cages, and appeared along the luminal surface of the alveolar epithelium. Moreover, we observed a progressive reduction in AT2:cage associations, accompanied by decreased AT2 density, alveolar simplification, and disruption of the elastin network at later stages (Fig. 4, C to F, and fig. S7, A and B). Consistently, mutant AT2s showed impaired attachment *in vitro* (fig. S7, C and D). These findings suggest that AT2 cell-intrinsic actin cytoskeleton mediated attachment controls elastin architecture.

**Fig. 4.**
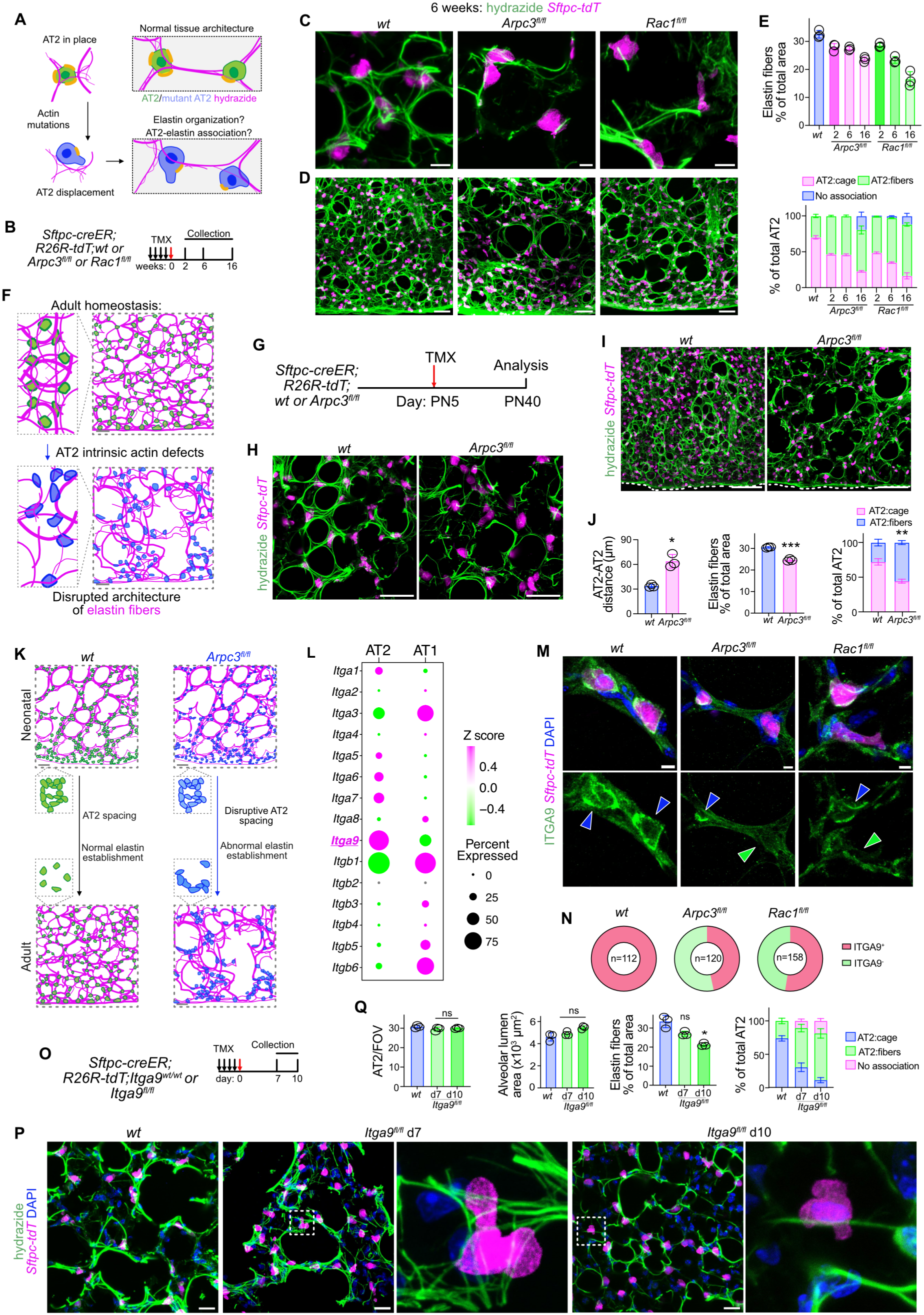
Local AT2-elatin organization contributes to tissue elastin architecture. **A and B.** Schematic illustrating the experimental hypothesis (A) and workflow (B) using the *Sftpc-creER;R26R-tdT;Arpc3^fl/fl^ or Rac1^fl/fl^* AT2-specific actin perturbation models. **C and D.** Hydrazide staining showing the AT2-elastin fiber organization pattern (C, max projections: 20μm. Scale bars: 10μm) and the elastin architecture (D, max projections: 60μm. Scale bars: 50μm) in control and AT2-specific *Arpc3-* or *Rac1-*depleted lungs. **E.** Quantification of % elastin fiber coverage/area and % AT2s showing the AT2:cage pattern, AT2:fiber pattern or no association. N = 3 mice per time point or condition. **F.** Schematic illustrating that AT2 intrinsic defects in actin that lead to defective cell attachment give rise to simplified, disorganized elastin architecture at the tissue level. **G.** Experimental schematic of depleting *Arpc3* in AT2s during postnatal development from PN day-5 to day-40. **H and I.** Hydrazide staining showing the AT2-elastin fiber organization pattern (H, max projections: 30μm. Scale bars: 10μm) and the elastin architecture (I, max projections: 100μm. Scale bars: 50μm) in control and PN40 AT2-specific *Arpc3-*depleted lungs. **J.** Quantification of the closest distance between two AT2s, % elastin fiber coverage/area and % AT2s showing the AT2:cage or AT2:fiber pattern. Two-tailed unpaired t-test with Welch’s correction, \**P* < 0.05, \*\**P* < 0.01, \*\*\**P* < 0.001. N = 3 mice per condition. **K.** Schematic illustrating that AT2 intrinsic defects in actin that lead to defective cell spacing during postnatal development give rise to simplified, disorganized elastin architecture at tissue-level. **L.** Dot plot showing the expression of integrin genes in the alveolar epithelial cell types in the adult mouse lung (reanalyzed from GSE218665). **M.** Immunostaining for ITGA9 showing its localization and expression in control and *Arpc3-* or *Rac1-depleted* AT2s. ITGA9^+^: blue arrowheads, ITGA9^-^: green arrowheads. Scale bar: 5μm. **N.** Quantification of % AT2s showing ITGA9 expression. N = 3 mice per condition. **O.** Experimental schematic of depleting *Itga9* in AT2s. **P.** Hydrazide staining showing the AT2-elastin fiber organization pattern and the elastin architecture in control and AT2-specific *Itga9-*depleted lungs. Max projections: 20μm. Scale bars: 20μm. **Q.** Quantitation of AT2 cell number in a given area (212.13×212.13 μm^2^), alveolar lumen area, % of elastin fiber coverage/area and % of AT2s showing the AT2:cage pattern, AT2:fiber pattern or no association. One-way ANOVA with the Geisser-Greenhouse correction followed by Dunnett’s multiple comparison test comparing to *Itga9^wt/wt^* control. \**P* < 0.05, ns, not significant, N = 3 mice per time point or condition.

Because the distance between AT2s widens as the postnatal elastin network matures (Fig. 1K, and fig. S2I), we next tested whether defective AT2 positioning during development influences fiber organization. We deleted *Arpc3* in AT2s at PN5 and analyzed the lungs at PN40 (Fig. 4G). Mutant AT2s failed to establish a uniform distribution and showed decreased spacing between AT2s. These changes were accompanied by defects in the local AT2-elastin arrangement and the larger fishnet-like network (Fig. 4, H to K, and fig. S7E). Thus, altered AT2 attachment during alveolar development was associated with disrupted establishment of the elastin architecture.

The changes in AT2 attachment prompted us to examine integrins that might mediate AT2-ECM interactions. Analysis of previously described studies showed enrichment of *Itga9* in AT2 relative to AT1s (Fig. 4L) (*28*, *29*). This integrin was also expressed in developing AT2s (fig. S8A), and immunostaining localized ITGA9 to the basolateral surface of AT2s in neonatal and adult lungs as well as in organoids (fig. S8, B to D). Notably, ITGA9 staining was reduced in a subset of *Arpc3*- or *Rac1*-deficient AT2s (Fig. 4, M and N), suggesting a relationship between the actin cytoskeleton and ITGA9-associated cell attachment.

We next asked whether ITGA9 expression changes as AT2s become activated during repair. Following BHT injury or *in vitro* differentiation, ITGA9 expression decreased as AT2s transitioned to differentiation, in some cells preceding the loss of AT2 marker LAMP3 (fig. S8, E to G) (*30*, *31*). Reanalysis of our published AT1- and AT2-ablation datasets (*17*, *27*) similarly revealed transient downregulation of *Itga9* in activated and migratory AT2 populations (fig. S8, H and J). Immunostaining further showed reduced basolateral ITGA9 in elongated AT2s relative to adjacent cuboidal AT2s (fig. S8, I and K). Together, these findings indicate that ITGA9 expression and localization vary with AT2 cell state during regeneration.

To directly test whether ITGA9 contributes to the AT2 attachment and elastin organization, we deleted *Itga9* specifically in AT2s (Fig. 4O, and fig. S8, L and M). Interestingly, by day-7, a significantly smaller proportion of mutant AT2s occupied elastin cages, even though AT2 density and alveolar dimensions remained largely unchanged (Fig. 4, P and Q). Elastin fiber coverage subsequently decreased by day-10 (Fig. 4Q). These results suggest that disruption of ITGA9-dependent AT2 attachment can alter local AT2-elastin associations before major changes in cell abundance or alveolar size, implicating these interactions in the maintenance of elastin architecture.

### AT2-elastin organization is altered in aging, lung disease, and oncogenic gene-induced AT2 cell hyperplasia

Elastin disorganization is a common feature in many age-associated lung diseases. Therefore, we next asked whether the AT2-elastin relationship is altered during aging, when epithelial cell abundance and tissue organization change. Consistent with previous studies, aged human lungs showed enlarged alveolar spaces and fewer AT2s relative to young lungs (fig. S9A). Analysis of human and mouse AT2 transcriptomes revealed age-associated changes in cell-adhesion programs, including reduced E-cadherin expression (fig. S9, B to G). Consistent with these observations, mouse lungs showed progressive alveolar enlargement and declining AT2 density with age, accompanied by decreased elastin fiber coverage (Fig. 5, A and B, and fig. S9H). Interestingly, the fraction of AT2s expressing ITGA9 was also reduced (Fig. 5, A and C). These findings suggest that aging is associated with changes in AT2 abundance, cell attachment-related programs, and elastin organization.

**Fig. 5.**
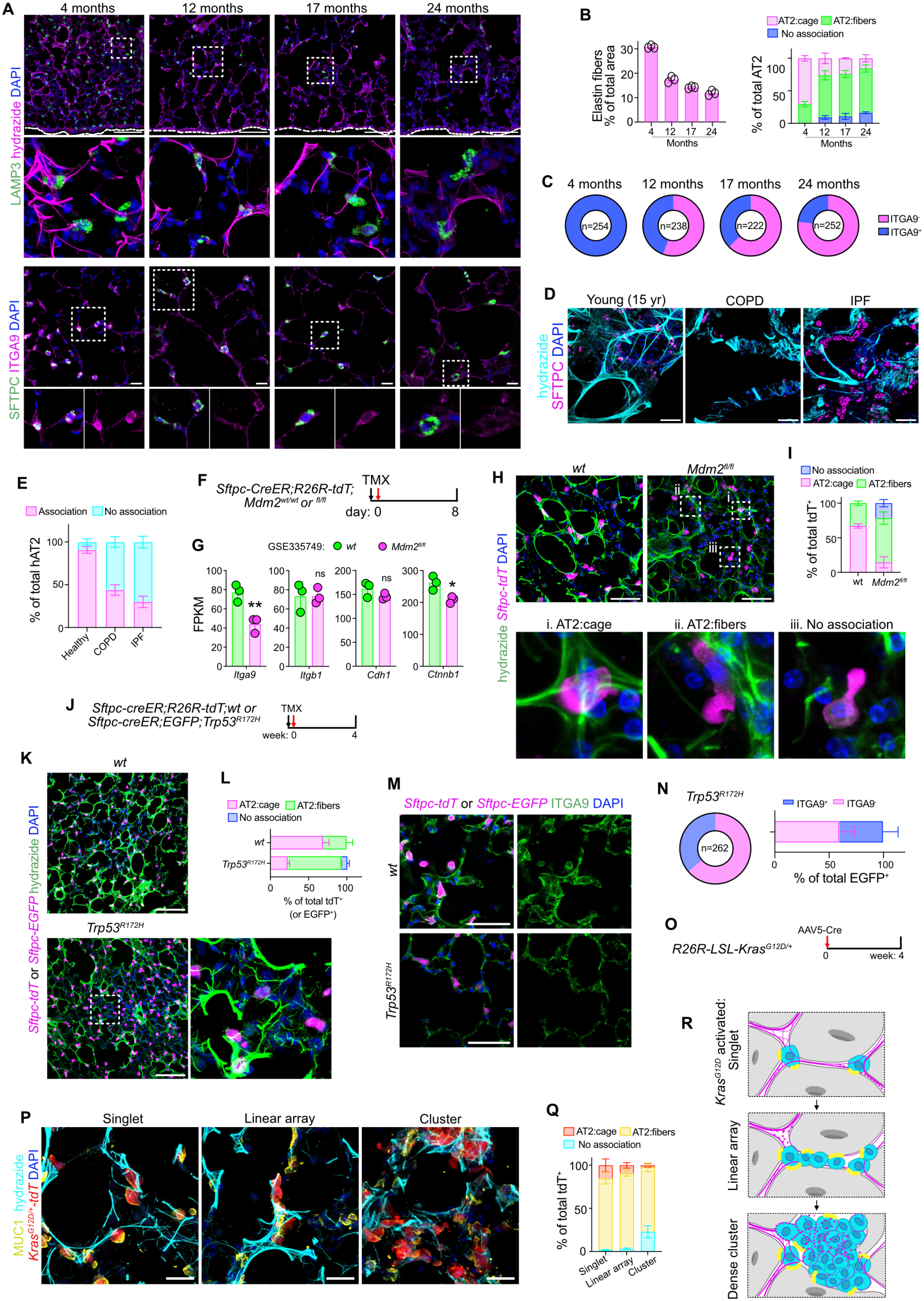
Aging, chronic lung diseases and oncogenesis associate with disrupted AT2-elastin patterning and tissue architecture. **A.** Immunostaining for LAMP3 and hydrazide showing the elastin architecture and AT2-elastin fiber organization with age in mice. Max projections: 10μm. Scale bars: 100μm. Immunostaining for SFTPC and ITGA9 showing the gradual loss of ITGA9 in AT2s during aging. Max projections: 10μm. Scale bars: 20μm. **B.** Quantification of % elastin fiber coverage/area and % of AT2s showing the AT2:cage pattern, AT2:fiber pattern or no association. N = 3 mice per time point. **C.** Quantitation of ITGA9 expression in AT2s in aging lungs. N = 3 mice per time point. **D.** Immunostaining for SFTPC and hydrazide in human healthy, COPD, and IPF lungs showing altered organization of elastin fibers and AT2-elastin association. Max projections: 20μm. Scale bars: 50μm. **E.** Quantification of % human AT2s showing association or no association with elastin fibers. N = 3 individuals for each condition. **F.** Experimental schematic of activating the TP53 signaling pathway via depleting *Mdm2* in AT2s. **G.** Bar plots showing the expression of *Itga9*, *Itgb1*, *Cdh1,* and *Ctnnb1* in control and *Mdm2-*depleted AT2s by bulk RNA-seq (Reanalyzed from GSE335749). Unpaired Student’s *t* test with Welch’s correction. *Itga9: P* = 0.0097, *Itgb1: P* = 0.9948, *Cdh1: P* = 0.2210, *Ctnnb1: P* = 0.2210, *Ctnnb1: P* = 0.0363. **H.** Hydrazide staining showing the AT2-elastin fiber organization pattern and the elastin architecture in control and AT2-specific *Mdm2-*depleted lungs. Max projections: 20μm. Scale bars: 50μm. **I.** Quantification of % AT2s showing the AT2:cage pattern, AT2:fiber pattern, or no association corresponding to I. N = 3 mice per condition. **J.** Experimental schematic of activating the TP53 signaling pathway via expressing *Trp53^R172H^* in AT2s. **K.** Hydrazide staining showing the AT2-elastin fiber organization pattern and the elastin architecture in control and AT2-specific *Trp53^R172H^-*activated lungs. Max projections: 20μm. Scale bars: 100μm. **L.** Quantification of % AT2s showing the AT2:cage pattern, AT2:fiber pattern, or no association corresponding to L. N = 3 mice per condition. **M.** Immunostaining for ITGA9 showing the loss of ITGA9 in some *Trp53^R172H^-*activated AT2s. Max projections: 20μm. Scale bars: 50μm. **N.** Quantitation of ITGA9 expression in AT2s in AT2-specific *Trp53^R172H^-*activated lungs. N = 3 mice. **O.** Experimental schematic of activating *Kras^G12D^* via intranasal AAV5-Cre delivery into *R26R-LSL-Kras^G12D/+^* mice. **P.** Immunostaining for MUC1 and hydrazide showing the organization of *Kras^G12D^*-activated cells and elastin fibers. Max projections: 20μm. Scale bars: 20μm. **Q.** Quantification of % *Kras^G12D^*-activated cells present as singlets, linear arrays and dense clusters showing the AT2:cage pattern, AT2:fiber pattern, or no association corresponding to Q. N = 3 mice. **R.** Schematic illustrating that *Kras^G12D^*-activated AT2s undergo hyperplasia and give rise to local elastin disorganization.

To determine whether similar changes occur in human lung disease, we analyzed tissues from patients with chronic obstructive pulmonary disease (COPD) and idiopathic pulmonary fibrosis (IPF). Both conditions showed abnormal elastin architecture and reduced AT2-elastin associations (Fig. 5, D and E, and fig. S10A). Pathway analyses identified enrichment of TP53-related programs in aged and IPF AT2s (fig. S10, B and C). We therefore examined whether direct activation of TP53 affects the AT2-elastin arrangement. First, we deleted *Mdm2* specifically in AT2s to stabilize endogenous TP53 (*17*). Loss of *Mdm2* alone specifically in AT2s showed reduced *Itga9* expression and ITGA9 staining (Fig. 5, F and G, and fig. S10, D and E) and a marked decrease in elastin-cage associations (Fig. 5, H and I). In a second model, ectopic expression of mutant *Trp53^R172H^*(*32*), similarly disrupted AT2-elastin associations and reduced ITGA9 staining (Fig. 5, J to N). Although these genetic perturbations act through distinct mechanisms, both were associated with altered AT2-ECM contacts.

We then investigated whether increased AT2 abundance also alters elastin organization in an oncogenic setting. Using a *KrasG12D* model (Fig. 5O), we observed mutant AT2s as isolated singlets, linear arrays along alveolar walls, or dense clusters (Fig. 5P, and fig. S11A). Interestingly, as local mutant cell abundance increased densities, the stereotyped AT2-elastin association became progressively less apparent. Dense clusters were accompanied by pronounced distortion of the surrounding elastin fiber network (Fig. 5, Q and R).

To explore molecular changes associated with these phenotypes, we reanalyzed published single-cell data (*33*) from oncogene-induced AT2s. *KrasG12D*-mutant populations showed reduced expression of adhesion-associated genes and increased expression of migration-related genes (fig. S11B). In an *Itga2*-positive high-plasticity population associated with invasive behavior (*34*, *35*), *Itga9* was reduced, whereas *Ezr* and *Mmp14* were increased (fig. S11, C and D). Because MMP14 has been implicated in cell migration and elastin degradation (*16*, *36*), we further examined elastin in these regions. Immunostaining revealed fragmented elastin structures around ITGA2-positive mutant foci (fig. S11E). Together, these analyses suggest that alterations in AT2 cell number and intrinsic state are associated with disruption of AT2-elastin spatial organization across aging, disease, and oncogenic-induced AT2 expansion.

## Discussion

Here, we propose that alveolar epithelial stem cells not only reside within the extracellular matrix (ECM) but also contribute to its spatial organization. Although fibroblasts produce elastin, changes in AT2 cell abundance and defects in their attachment disrupt the alveolar elastin network, suggesting that stem cells help organize tissue ECM architecture. This model has broader implications for lung diseases, particularly emphysema, in which disruption of elastic fibers compromises alveolar architecture and function (*4*, *15*, *19*, *37–41*). Similar principles may extend to other complex organs. For example, perturbations of intestinal crypt stem cells or mammary stem cells may influence the organization of the underlying ECM, and analogous relationships may exist in the kidney and other epithelial tissues.

Importantly, our findings suggest that elastin organizations depend not only on AT2 cell numbers but also on their intrinsic properties (fig. S11F). Disruption of cytoskeletal regulators ARPC3 or RAC1, as well as loss of ITGA9, altered AT2–elastin associations and network organization. Thus, defects in cytoskeletal dynamics or integrin-mediated attachment may disrupt elastin architecture even without substantial AT2 depletion. Such changes could alter the mechanical properties of alveoli and ultimately impair lung physiology, as observed in diseases such as emphysema. We speculate that genetic alterations and environmental exposures that affect AT2 cytoskeletal organization or integrin-mediated attachment may contribute to progressive elastin disorganization and disease pathogenesis.

At the molecular level, AT2s express NEU1, CTSA, and GLB1, components associated with the elastin receptor complex (ERC), which recognizes elastin-derived peptides. Tropoelastin, the soluble precursor of elastin, can also interact with integrins, including αvβ3 and αvβ5 (*42*, *42*, *43*, *43–47*, *47*, *48*). Interestingly, loss of *Neu1* disrupts elastic fiber assembly and causes alveolar simplification (*49*). Whether the ERC cooperates with ITGA9 to regulate AT2–elastin interactions remain to be determined.

Our findings also provide a structural framework for understanding the unique multi-apical polarity of AT2s, which allows individual cells to face multiple neighboring alveolar sacs (*27*, *50*). Recent studies have shown that emerging AT2s can establish connections between neighboring epithelial lumens through a process termed *interlumenal junctioning*, potentially facilitating the “stitching” of developing alveoli (*51*). We speculate that this process may position AT2s within the interstitium at the junctions of neighboring alveolar sacs, where they become surrounded by elastin fibers, forming the cage-like structures described here. Similar mechanisms may contribute to rebuilding the alveolar architecture following injury. Notably, our findings suggest a reciprocal relationship between AT2s and elastin: AT2s contribute to elastin network organization, whereas elastin provides a structural niche and potential tracks for AT2 migration during repair. These findings extend earlier histological observations that AT2s preferentially associate with thick elastic fibers in human alveoli (*22*) and provide a framework for understanding how these associations are established and remodeled.

Together, our findings expand the role of tissue stem cells beyond generating replacement cell types. We propose that AT2s also contribute to rebuilding the extracellular framework required for tissue organization and function (fig. S11F). This model has important implications for distal lung diseases, including emphysema, fibrosis, and lung cancer, in which epithelial dysfunction and ECM disorganization frequently coexist.

## Supporting information

All Supplemental Materials

## Acknowledgments

We thank P.R. Tata lab members, A. Tata lab members and D. Virshup lab members for fruitful discussions, and B. Hogan for critical reading of the manuscript. We thank M. DiPersio (Albany Medical College) for sharing the *Itga9*^flox/flox^ mice. We thank A. Jetten (NIEHS) for sharing the SPRR1A antibody.

## Author contributions

S.L. co-designed and performed experiments, analyzed data, and co-wrote the manuscript. A.K. co-designed and performed *in vivo* experiments. V.K.D. performed mouse pneumonectomy surgeries. J.M, K.T., and N.M. performed in vivo experiments. A.T. provided reagents and human samples. P.R.T. conceived, co-designed, supervised the work, and co-wrote the manuscript. All authors reviewed and edited the manuscript.

## Data, code, and materials availability

All data are available in the main text or the supplementary materials.

## Supplementary Materials

Materials and Methods

Figs. S1 to S11

References (*52*-*74*)

