## Supplementary material for "Dynamic coupling of epithelial stem cells and elastin networks shapes lung architecture": All Supplemental Materials

### Materials and Methods

#### Animals

C57BL/6J (stock number 000664, Jackson Laboratory), *Sftpc-cre/ERT2* (stock number 028054, Jackson Laboratory (*52*)), *Rosa26R-CAG-lsl-tdTomato (Ai14)* (stock number 007914, Jackson Laboratory), *Rosa26R-lsl-DTA* (stock number 006331, Jackson Laboratory (*53*)), *Rosa26R-lsl-DTR* (stock number 007900, Jackson Laboratory (*54*)), *Ager-cre/ERT2* (stock number 036942, Jackson Laboratory (*55*)), $Mdm2^{tm2.1Glo}$/J (stock number 031614, Jackson Laboratory), *B6.129S4-Krastm4Tyj/J* (stock number 008179, Jackson Laboratory (*56*)), *Tg(SFTPC-GFP)* (*57*), *B6.129(Cg)-Gt(ROSA)26Sortm4(ACTB-tdTomato,-EGFP)Luo/J* (stock number 007676, Jackson Laboratory (*58*), *B6.Cg-Arpc3tm1Ssod/J* (stock number 037046, Jackson Laboratory (*59*), *Rac1tm1Djk/J* (stock number 005550, Jackson Laboratory (*60*), *B6.129S4(Cg)-Trp53tm2.1Tyj/J* (stock number 008183, Jackson Laboratory (*61*)) were maintained on a C57BL/6J background. *Itga9tm2Des* (*62*) received from a mixed background and crossed with C57BL/6J mice.

For all lineage tracing or loss of function experiments (with exceptions noted below), 2-5 doses of tamoxifen (TMX) (0.1 mg/g body weight) (Sigma-Aldrich, T5648) were administered intraperitoneally. For *Ager-creER* based ablation, 5 doses of tamoxifen (0.2 mg/g body weight) were used. For bleomycin injury, mice were administered 2.5U/kg bleomycin (Sigma-Aldrich, 1076308) intranasally under isoflurane anesthesia and monitored daily. Diphtheria toxin was administered at a dose of 3 μg/mouse for AT1 ablation via intraperitoneal administration to *Ager-creER;R26R-DTR* mice. Butylated hydroxytoluene (BHT) (Sigma-Aldrich, W218405) was administered via intraperitoneal (IP) injection at a dose of 225 mg/kg. To induce AT2 hyperplasia, we intranasally administered AAV5-Cre (SignaGen Laboratories, SL100820) at a dose of $2.5 \times 10^{10}$ GC per mouse in sterile PBS to *KrasLSL-G12D/+;R26R-LSL-tdTomato* mice. To ablate AT2s in *Sftpc-creER;R26R-tdTomato* mice, AAV5-DTR was administered intranasally at a dose of $2.5 \times 10^{10}$ GC per mouse in sterile PBS. Diphtheria toxin was administered at a dose of 1 μg/mouse via intraperitoneal administration. Both male and female mice between 8 and 16 weeks of age (unless otherwise indicated for embryonic, postnatal and aged experiments) were used for experiments. All animal experiments were approved by the Duke University Institutional Animal Care and Use Committee in accordance with US National Institutes of Health guidelines.

#### Human lung tissues

Excised sub-transplant-quality human lung tissues from donors without pre-existing chronic lung diseases were procured from the Biorepository and Precision Pathology Center (BRPC) at Duke University, under a protocol approved by the Duke University Institutional Review Board (Pro00082379). Informed consent was obtained from all participants where necessary.

#### Mouse tissue preparation and sectioning

Mouse lungs were inflated with 1-2% low-melting point agarose dissolved in PBS and fixed with 4% Paraformaldehyde (PFA) (Sigma-Aldrich, P6148) at RT for 30 min (postnatal lungs up to PN14) or 2-4 h. For OCT block preparation, lung lobes were separated, washed in PBS, and incubated overnight in 30% sucrose at 4°C. Lobes were subsequently incubated in 1:1 30%

sucrose:OCT for 1h followed by embedding in OCT blocks and cryosectioning. For all tissue imaging, sections were collected at 35μm. For wholemount imaging, fixed lung lobes were separated, washed in PBS. Lobes were stored in PBS at 4°C until further processing.

#### Human lung tissue preparation and sectioning

Human lungs were fixed with 10% formalin (VWR, MFCD00003274) at room temperature (RT) for 4-6 h. Human OCT blocks were prepared following the same protocol as used for mouse samples as described above. Sections were collected at 35 μm for regular imaging, and 100 μm for thick human lung tissue imaging.

#### Partial left lobe pneumonectomy (PNX)

Partial left-lobe PNX was performed as previously described (*63*). Briefly, animals were anesthetized by inhalation of 3% isoflurane in an induction chamber, and anesthesia was maintained via peroral tracheal intubation with a 22G catheter (ventilation set with MiniVent, 200-300ul/stroke). The left thoracic wall was shaved and disinfected with betadine and ethanol. Buprenorphine-SR was administered subcutaneously as an analgesic. A 1-1.5cm incision was made over the left rib cage and skin retracted, followed by a small incision in the intercostal space between the fifth and sixth ribs and expanded using a retractor. The left lobe of the lung was lifted out of the rib cage, and the pulmonary vessels and left bronchi were ligated with a surgical clip. The left lung was resected, and the rib cage sutured shut. Outer skin was stapled shut. Bupivicaine was administered locally to the incision site. Mechanical ventilation was ceased once mice returned to spontaneous breathing on room air. Mice were then extubated and allowed to recover in a cage on a heat source. Saline, 1 mL at 0.9% sodium chloride (USP), was given intraperitoneally to replace fluid/blood loss. Animals were monitored every 15 min until ambulatory and then at least twice daily for 72 h. For the combined PNX and AT2 ablation double injury model, *Sftpc-creER;R26R-mTmG;R26R-DTA* mice were administered 3 doses of tamoxifen (0.1 mg/g body weight) and PNX was performed 4 days after the last tamoxifen administration.

#### Mouse lung tissue dissociation and AT2 cell isolation

Lung dissociation and AT2 cell isolation were performed as described previously (*31*, *64*). Briefly, lungs were inflated with an enzyme dissociation solution (450U/ml Collagenase I (Worthington, LS004197), 5U/ml Dispase (Corning, 354235), and 0.33U/ml DNase I (Roche, 10104159001), in PBS). The lung lobes were separated, minced, and incubated in the enzyme solution at 37°C for 25–35 min. Dissociation was quenched with an equivalent volume 10% FBS/PBS and strained through a 100μm strainer. The cell pellet was resuspended in red blood cell lysis buffer (100 μM EDTA, 10 mM $KHCO_3$, 155 mM $NH_4Cl$) for 2 min, followed by quenching with 10% FBS/PBS and filtration through a 40μm strainer. The cell pellet was resuspended in DMEM + 2% BSA and stained with the following antibodies: CD31 (Thermo Fisher, 4800311-82), CD45 (Thermo Fisher, 48-0451-82), EpCAM (BioLegend, 118233), PDGFRα (BioLegend, 135905) and Lysotracker (Thermo Fisher, L7526). Sorting was performed using a BD FACS Vantage SE, SONY SH800S or MA900.

#### Mouse AT2 culture

Mouse AT2s were isolated via FACS and expanded as AT2 organoids as previously described (*31*). AT2s cultured for expansion on Collagen I (Wako Chemicals, 631-00653) or for rapid differentiation on 5% Matrigel were sub-cultured from established AT2 organoids as previously described (*30*). One day after seeded on 5% Matrigel, AT2s were fixed by 4% PFA for immunostaining. Mouse AT2s were cultured in the previously described SFFF medium (*31*). Mouse AT2s isolated from *R26R-LSL-Arpc3*$^{fl/fl}$ and *R26R-LSL-Rac1*$^{fl/fl}$ lungs were seeded in 96-well plate coated with Collagen I at a density of 5k cells/well. Adenovirus encoding Cre recombinase co-expressing GFP (Ad-Cre-GFP, SL100706) and GFP alone (Ad-GFP, SL100708) were purchased from SignaGen Laboratories and added to AT2 cultures at a 1:8000 dilution. AT2s were infected by adding virus stocks directly to the culture medium. After an overnight incubation at 37°C, the infection medium was replaced with fresh culture medium. Cells were fixed 7 days after virus addition and stained for 100 ng/mL DAPI at RT for 15 min for assessing cell attachment by counting and comparing cell numbers. Cell culture media were changed every other day. All cell cultures were maintained at 37°C in 5% $CO_2$.

#### Immunofluorescence staining of mouse tissues

OCT sections were brought to room temperature and washed in PBS. Antigen retrieval was performed in citrate buffer, pH 6.0 (Sigma-Aldrich) using a water bath (95°C for 10–12 minutes). Sections were washed with 0.2% Triton in PBS (PBST), incubated in blocking buffer (1% BSA in 0.2% PBST) for 1h, and then stained with primary antibody for 2h at RT or overnight at 4°C. Following primary antibody incubation, tissues were washed three times in PBST followed by incubation with secondary antibody in blocking buffer for 1h. Sections were washed with PBST and coverslips were mounted with Fluoromount-G reagent with DAPI (Thermo Fisher, 00-4959-52). For wholemount staining on lung lobes, intact lobes were permeabilized with 1% Triton in PBS containing 1% BSA for blocking and stained with 0.2 μg/ml fluorescent hydrazide at 4°C overnight, followed by three washes with 1% Triton in PBS. Lobes were cleared using the CUBIC material as previously described (*65*).

#### Immunofluorescence staining of human tissues

Human OCT sections (both 35 μm and 100 μm sections) were brought to room temperature and washed in PBS. Antigen retrieval was performed in citrate buffer, pH 6.0 (Sigma-Aldrich, C9999) using a water bath (95°C for 10-12 minutes). Sections were washed with PBST (0.2% for 35 μm and 0.5% for 100 μm), incubated in blocking buffer (1% BSA in 0.2% or 0.5% PBST depending on the tissue thickness) for 1h, and then stained with primary antibody for 2h at RT or overnight at 4°C. Following primary antibody incubation, tissues were washed three times in PBST followed by incubation with secondary antibody in blocking buffer for 1h. Sections were washed with PBST and coverslips were mounted with Fluor G reagent with DAPI.

#### Immunofluorescence staining of cultured cells

AT2s cultured on Collagen I or 5% Matrigel coated coverslips were fixed in wells with 4% PFA at RT for 15 min. They were washed 3 times for 5 minutes each with PBS, permeabilized in 0.2% Triton X-100 in PBS (PBST), and incubated with 1% BSA in 0.2% PBST for 30 min at RT, followed by primary antibodies at 4°C overnight. Samples were then washed 3 times in PBST, incubated with secondary antibodies for 1h at RT, washed with 0.2% PBST 3 times. Coverslips are mounted to microscope slides with Fluor G reagent with DAPI.

#### Immunofluorescence staining of mouse AT2 organoids

AT2 organoids were recovered from 50% Matrigel droplets using Corning Matrigel Cell Recovery Solution (Corning, 354253) and fixed with 4% PFA for 20 min on ice. Samples were washed in 0.2% PBST, permeabilized in 0.5% PBST for 30 min and washed in 0.2% PBST. After blocking in 1% BSA in 0.5% PBST for 1h at 4°C, samples were incubated in primary antibodies in the blocking solution at 4°C over 2 nights. After sufficient washes, samples were incubated in secondary antibodies and 100 ng/mL DAPI at 4°C overnight followed by washes.

#### Image acquisition and processing

Confocal z stacks of single planes were acquired on an Olympus FV3000 confocal microscope using 10X, 20X, 40X, and 30X objectives. Images are presented as a z-projection over different thickness as indicated. Image processing and visualization were performed in ImageJ or Imaris software (Bitplane). Images of *R26R-LSL-Arpc3*$^{fl/fl}$ and *R26R-LSL-Rac1*$^{fl/fl}$ AT2s cultured in 96-well plates were acquired with a Zeiss Axiovert 200 wide-field microscope with a 1.25X objective for whole-well imaging after fixation and DAPI staining (100 ng/mL). Images were processed using ImageJ to quantify $GFP^+DAPI^+$ (control conditions) and $tdT^+DAPI^+$ (*Arpc3*$^{fl/fl}$- and *Rac1*$^{fl/fl}$-depleted conditions) for comparison.

#### 3D reconstruction

Representative images for wholemount mouse lungs were 3D reconstructed using Imaris software (Bitplane). Marker intensities are individually normalized thresholds for intensity and contrast, and removal background noise.

#### Live imaging of lung lobes

Lungs were dissected, inflated with 1.5% low-melting agarose dissolved in PBS, and separated after the agarose was solidified. Whole lobes were stained with 500 ng/ml hydrazide (hydrazide-568 or hydrazide-647) in Advanced DMEM/F12 media (Gibco, 12634-010) for 60-90 min to visualize elastin fibers. Accessory lobes were live-imaged in DMEM/F12 media in a 35 mm glass bottom dish using an Olympus FV3000 confocal microscope with a 20x objective. Images were taken with a 1.5 or 2 μm Z step-size. For live-imaging experiments on BHT injured lungs, *Sftpc-GFP* mice were collected on day-3 or 17 after BHT administration. For AT2-ablated lungs, *Sftpc-creER;R26R-tdT;R26R-DTA* mice and *Sftpc-creER;R26R-mTmG;R26R-DTA* mice received three doses of TMX administration were collected 4 days or 14 days after the last dose of TMX.

#### Gene expression analysis of published bulk RNA sequencing

Gene expression profiles in the *Mdm2*$^{wt/wt}$ and *Mdm2*$^{fl/fl}$ AT2s were extracted from the bulk RNA-seq dataset (GSE335749) previously generated and published by our group (*66*). Normalized expression values are represented as FPKM and plotted in Graphpad Prism.

#### Reanalysis of published single cell transcriptomic libraries

The following datasets were retrieved from the NCBI Gene Expression Omnibus (GEO) under accession codes GSE218665 (*17*), GSE173878 (*27*), GSE160876 (*67*), GSE165063 (*68*), GSE281219 (*69*), GSE186246 (*70*), GSE132914 (*41*), and GSE247505 (*71*). Raw or processed gene count tables with de-multiplexed and aligned reads were loaded into R (v4.3.3) and reanalyzed using the Seurat R package (v5.3.1). Principal component analysis was performed for dimensional reduction. Cell clusters were identified using a shared nearest neighbors (SNN)-

based algorithm. UMAP rendering was performed to visualize the clusters. Specific cell clusters were identified based on enrichment for canonical cell-types markers. Cells belonging to populations of interest were subset using the subset() function and re-clustered. All UMAP and dot plot visualization was performed using Seurat package commands. Normalized gene expression levels in different conditions were visualized using Seurat package commands or ggplot2. Differentially expressed genes (DEGs, >= 2 log2 fold change) were used as input for Enrichr (*72*) query to determine the top enriched Gene Ontology (GO) cellular components and MSigDB hallmark pathways (*72*).

#### Image analysis and quantitation

##### ***Alveolar lumen area***

Alveolar lumen area quantitation was conducted as previously described (*17*). Briefly, the single channel hydrazide images were inverted in pixel intensity to transform alveolar lumens into high-intensity regions in ImageJ. Automated segmentation of the alveolar lumens was performed using the pre-trained model of Cellpose (*73*). The resulting segmentation masks were processed in ImageJ to measure average alveolar lumen area for each image.

##### ***AT2 localization and association with respect to elastin fibers***

Quantification of the spatial association between AT2s and elastin fibers was manually performed in ImageJ. Maximum intensity projections were generated from confocal Z stacks of tissue sections with a standardized thickness of 20μm. AT2s are identified by *Sftpc-GFP*, *Sftpc-creER* driven *tdT* at homeostasis, SFTPC or LAMP3. Elastin fibers are labelled by hydrazide. AT2-elastin pattern is manually classified and scored based on the morphological association into three distinct categories: (i) AT2:cage pattern: AT2 localized in a cage-like elastin scaffold as shown in figure S1B, (ii) AT2:fiber pattern: AT2 showing physical contact with individual elastin fibers that do not organize into a cage-like scaffold as shown in figure S1B, and (iii) No association: AT2s do not show contact with nearby elastin fibers.

##### ***AT2 cell density as quantified by AT2 cell numbers in a given area***

To quantify AT2 cell numbers in a given area, automated image analysis pipelines were constructed using CellProfiler software (v4.2.8) (*74*) to process single confocal Z planes. Automated object identification (Primary Objects) based on AT2 markers (*Sftpc-GFP*, *Sftpc-creER* driven tdT at homeostasis, SFTPC or LAMP3) with optimized thresholding strategies (Otsu) was performed. Filtered objects were measured for count within standardized field of view (FOV) for downstream comparison, data visualization and statistical analysis.

##### ***Distance between two adjacent AT2***

To quantify the distance between adjacent AT2s, confocal Z stacks of 20 μm-thick lung sections were processed into Imaris software. AT2s were reconstructed using the Surfaces models based on cell identity markers (*Sftpc-GFP*, *Sftpc-creER* driven *tdT* at homeostasis, SFTPC or LAMP3). The shortest distance between adjacent AT2s was automatically calculated as Shortest Distance to Surface and exported using the built-in Imaris measurement module.

##### ***AT2 circularity***

AT2 cell circularity is used to indicate AT2 cell morphology. Single confocal Z stacks were preprocessed in ImageJ for background subtraction and contrast enhancement to optimize signal-to-noise ratio. Preprocessed images were then processed in CellProfiler using the MeasureObjectSizeShape module. AT2s were automatically segmented based on cell identity markers (*Sftpc-GFP*, *Sftpc-creER* driven tdT at homeostasis, SFTPC or LAMP3) to generate Primary Objects for morphological parameters. AT2 cell circularity was calculated using the standard formula: $\text{Circularity}=4\pi\times(\text{Area}/\text{Perimeter}^2)$, where a value of 1.0 indicates a perfect circle, and decreasing values represent increasingly elongated or irregular cell shape.

##### ***Numbers of $MUC1^+$ domains per AT2***

To quantify the number of $MUC1^+$ domains per AT2 cell, maximum intensity projections were generated from confocal Z stacks of tissue sections with a standardized thickness of 20μm. Individual AT2s were identified by cell identity markers (*Sftpc-GFP*, *Sftpc-creER* driven tdT at homeostasis, SFTPC or LAMP3). The discrete $MUC1^+$ domain in each AT2 cell were manually quantified using ImageJ and data were expressed as the number of $MUC1^+$ domain per AT2s.

##### ***Hydrazide coverage***

Elastin fiber organization is indicated by the coverage of hydrazide signals. Maximum intensity projections were generated from confocal Z stacks of tissue sections with a standardized thickness of 20μm. To restrict the analysis exclusively to the alveolar region, non-alveolar structures such as the airway, lymphatics and vessels shown in figure S1A were manually excluded using region-of-interest (ROI) masking. The hydrazide channel was processed using a consistent, standardized thresholding (Otsu) protocol applied across all experimental conditions. The percentage of hydrazide coverage was calculated as the fraction of the positive pixels relative to the total analyzed alveolar region. Measurements were collected for downstream statistical analysis in GraphPad Prism.

##### ***Correlation analysis of AT2 cell density and elastin fiber organization***

To evaluate the relationship between AT2 density and local elastin fiber organization, image analyses were performed on maximum intensity projections generated from 20 μm-thick confocal Z stacks. In ImageJ, standardized ROIs measuring 150x150 $\mu m^2$ were preprocessed exclusively within the alveolar region, with non-alveolar structures (the airway, lymphatics and vessels) manually excluded. Within each designated 150x150 $\mu m^2$ alveolar region, AT2 cell number and hydrazide coverage were simultaneously quantified. Pared datasets were imported into Graphpad Prism for statistical correlation and visualization.

##### ***Quantitation for ITGA9 expression and E-Cadherin (ECAD) expression in AT2s***

Maximum intensity projections were generated from confocal Z stacks of tissue sections with a standardized thickness of 20μm. AT2s were identified based on cell identity markers (*Sftpc-GFP*, *Sftpc-creER* driven tdT at homeostasis, SFTPC or LAMP3). $ITGA9^+$ or $ECAD^+$ AT2s were manually quantified.

#### Statistics and reproducibility

Statistical methods relevant to each figure are outlined in the figure legend. Sample size was not predetermined. All experiments were performed on at least three biological replicates. Replicate experiments were biological replicated with a mix of male and female mice randomly selected, and the quantitative values are presented as mean ± SEM unless indicated otherwise. Statistical analysis was performed in GraphPad Prism and R.

#### Antibodies:

Collagen IV (Millipore Sigma, AB769, 1:500)
Laminin (Sigma Aldrich, L9393, 1:500)
Fibronectin (Abcam, ab268020, 1:500)
MUC1 (Thermo Fisher, MA511202, 1:200)
LAMP3 (Synaptic Systems, 391005, 1:1000)
Pro-SFTPC (Proteintech, 10774-1-AP, 1:1000)
Elastin: kind gift from Dr. Robert Mecham University of Washington (1:500)
CTSA (Bioss, bs-6040, 1:100)
NEU1 (Proteintech, 67032-1-IG, 1:200)
GLB1 (Cell Signaling & Technologies, 27198, 1:100)
AGER (R&D Systems, MAB1179, 1:500)
KI67 (Invitrogen, 14-5698-82, 1:250)
ACTA2: actin α-Smooth muscle-FITC (Sigma-Aldrich, F3777, 1:500)
SPRR1A: kind gift from Dr. Anton Jetten NIEHS (1:200)
E-Cadherin (ECAD) (Invitrogen, 13-1900, 1:1000)
CD45 (BD Bioscience, 553078, 1:500)
ITGA9 (R&D Systems, AF3827, 1:200)
ITGA2 (Abcam, ab191548, 1:500)
CF 488 Hydrazide (Millipore, SCJ4600015, 0.2 μg/ml)
CF 568 Hydrazide (Sigma Aldrich, SCJ4600025, 0.2 μg/ml)
CF 647 Hydrazide (Sigma Aldrich, SCJ4600046, 0.2 μg/ml)
Alexa 647 Phalloidin (Biotum, 00041, 1:1000)
LEL-DyLight-488 (Vector Laboratories, DL-1174-1, 1:1000)
LEL-DyLight-649 (Vector Laboratories, DL-1178-1, 1:1000)

Secondary antibodies were all used at 1:1000 dilution and were as follows:
Alexa Fluor 594 donkey anti-goat IgG (Thermo Fisher, A11058)
Alexa Fluor 488 donkey anti-goat IgG (Thermo Fisher, A11055)
Alexa Fluor 488 donkey anti-rabbit IgG (Thermo Fisher, A21206)
Alexa Fluor 647 donkey anti-rabbit IgG (Thermo Fisher, A31573)
Alexa Fluor 647 donkey anti-goat IgG (Thermo Fisher, A21447)
Alexa Fluor 488 donkey anti-rat IgG (Thermo Fisher, A21208)
Alexa Fluor 594 donkey anti-rat IgG (Thermo Fisher, A21209)
Alexa Fluor 594 goat anti-rabbit IgG (Thermo Fisher, A21207)
Alexa Fluor 647 goat anti-rat IgG (Thermo Fisher, A21247)
Alexa Fluor 647 goat anti-rabbit IgG (Thermo Fisher, A21245)
Alexa Fluor 488 goat anti-hamster IgG (Thermo Fisher, A78963)
Aleca Fluor 647 goat anti-hamster IgG (Jackson ImmunoResearch, 127-605-099)

Figure S1

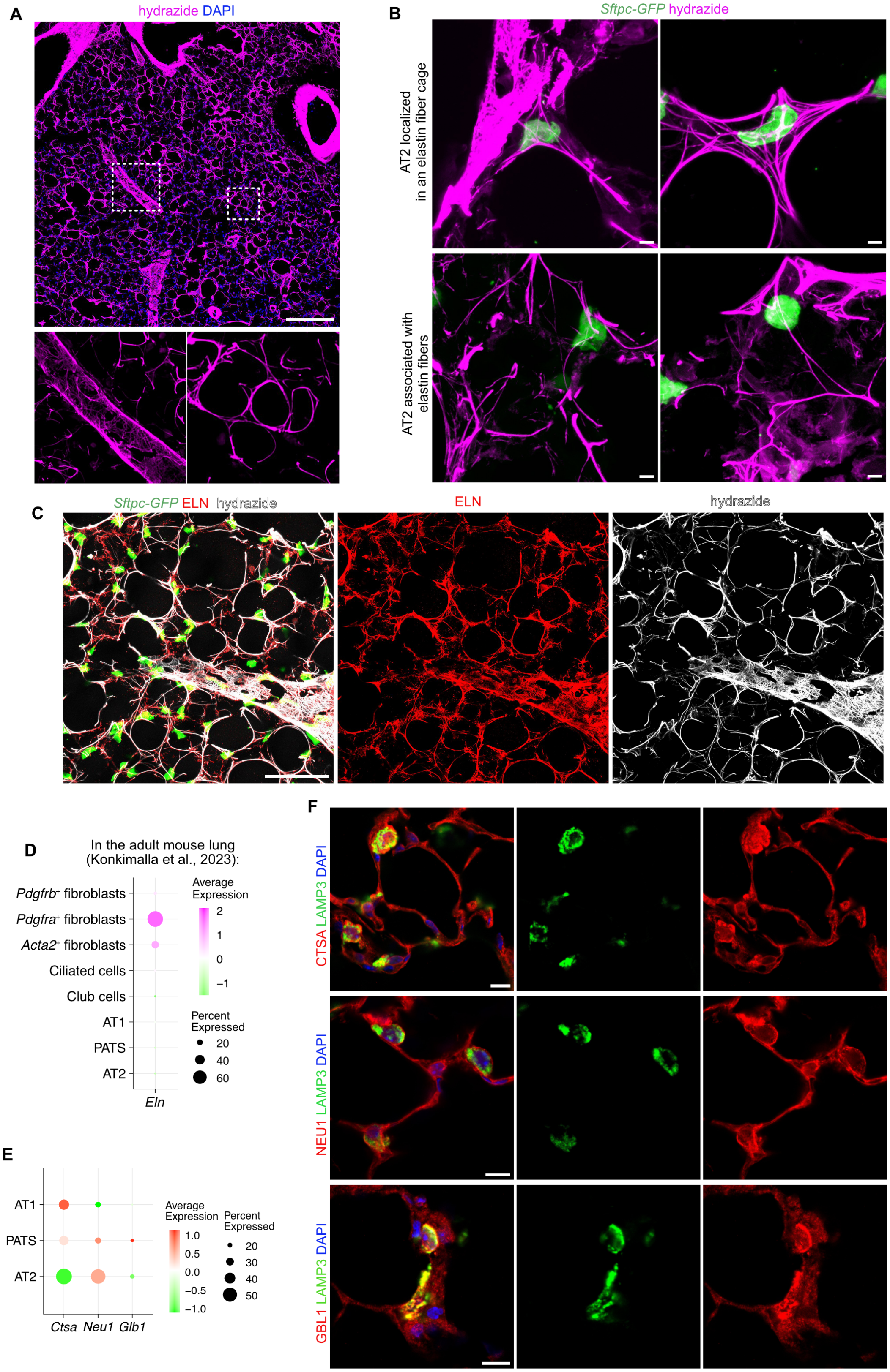


A
hydrazide DAPI
B
Sftpc-GFP hydrazide
AT2 localized in an elastin fiber cage
AT2 associated with elastin fibers
C
Sftpc-GFP ELN hydrazide
ELN
hydrazide
D
In the adult mouse lung (Konkimalla et al., 2023):
Pdgfrb⁺ fibroblasts
Pdgfra⁺ fibroblasts
Acta2⁺ fibroblasts
Ciliated cells
Club cells
AT1
PATS
AT2
Eln
Average Expression
2
1
0
−1
Percent Expressed
20
40
60
E
AT1
PATS
AT2
Ctsa
Neu1
Glb1
Average Expression
1.0
0.5
0.0
−0.5
−1.0
Percent Expressed
20
30
40
50
F
CTSA LAMP3 DAPI
NEU1 LAMP3 DAPI
GBL1 LAMP3 DAPI

**Fig. S1. Characterization of elastin fibers in the adult lung and the elastin receptor complex in adult AT2s.**

**A.** Hydrazide staining showing elastin fiber organization in the lung parenchyma, forming sheath-like sleeves surrounding the airway, lymphatics, and vessels, and a honeycomb-like network underlying the alveolar epithelium. Scale bar: 200μm.

**B.** 3D views showing AT2s are localized in a cage-like scaffold of elastin fibers (white arrowheads, AT2:cage) or associated with loosely arranged elastin fibers that are not present as a 3D scaffold (AT2:fibers). Max projections: 20μm. Scale bars: 5μm

**C.** Immunostaining for ELN and hydrazide in an adult homeostatic *Sftpc-GFP* lung. Max projection: 10μm. Scale bar: 100μm.

**D.** Dot plot showing the expression of *Eln* in main lung cell types in the adult homeostatic mouse lung (reanalyzed from GSE218665).

**E.** Dot plot showing the expression of *Ctsa*, *Neu1,* and *Glb1* in the alveolar epithelial cell types in the adult mouse lung (reanalyzed from GSE218665).

**F.** Immunostaining for CTSA, NEU1, and GLB1 in adult mouse AT2s (indicated by LAMP3). Scale bars: 10μm.

Figure S2

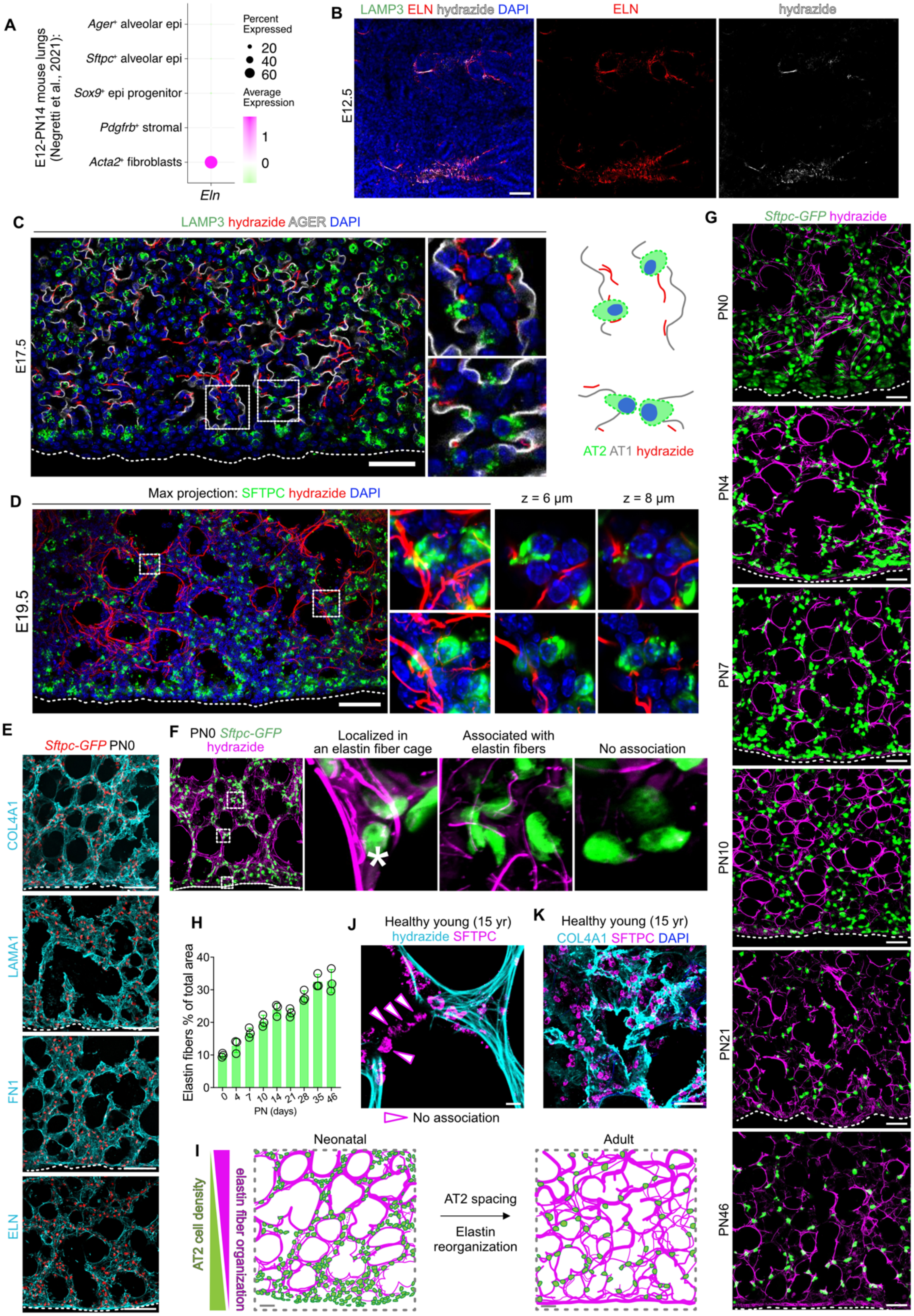


A
E12-PN14 mouse lungs (Negretti et al., 2021):
*Ager*$^+$ alveolar epi
*Sftpc*$^+$ alveolar epi
*Sox9*$^+$ epi progenitor
*Pdgfrb*$^+$ stromal
*Acta2*$^+$ fibroblasts
*Eln*
Percent Expressed
20
40
60
Average Expression
1
0
B
LAMP3 ELN hydrazide DAPI
ELN
hydrazide
E12.5
C
LAMP3 hydrazide AGER DAPI
E17.5
AT2 AT1 hydrazide
D
Max projection: SFTPC hydrazide DAPI
z = 6 μm
z = 8 μm
E19.5
E
*Sftpc-GFP* PN0
COL4A1
LAMA1
FN1
ELN
F
PN0 *Sftpc-GFP* hydrazide
Localized in an elastin fiber cage
Associated with elastin fibers
No association
*
G
*Sftpc-GFP* hydrazide
PN0
PN4
PN7
PN10
PN21
PN46
H
Elastin fibers % of total area
0
10
20
30
40
0
4
7
10
14
21
28
35
46
PN (days)
J
Healthy young (15 yr)
hydrazide SFTPC
No association
K
Healthy young (15 yr)
COL4A1 SFTPC DAPI
I
AT2 cell density
elastin fiber organization
Neonatal
AT2 spacing
Elastin reorganization
Adult

Fig. S2. **Characterization of elastin fibers and AT2-elastin fiber association in the developing lung.**

**A.** Dot plot showing the expression of *Eln* in main lung cell types in developing mouse lungs (reanalyzed from GSE160876 and GSE165063).

**B.** Immunostaining for ELN (the elastin protein) and hydrazide (a cross-linked elastin fiber marker) in a pseudoglandular stage mouse lung (E12.5). Scale bar: 50μm.

**C.** Immunostaining for LAMP3, AGER and hydrazide in an E17.5 lung and corresponding schematics showing the emergence of elastin fibers adjacent to embryonic AT2s. Scale bar: 50μm.

**D.** Immunostaining for SFTPC and hydrazide in an E19.5 lung showing the emergent spatial patterns of embryonic AT2s and elastin fibers. Max projection: 10μm. Scale bar: 50μm.

**E.** Immunostaining for COL4A1, LAMA1, FN1 and ELN in PN0 *Sftpc-GFP* lungs. Max projections: 20μm. Scale bars: 100μm.

**F.** Hydrazide staining showing the elastin architecture and AT2-elastin fiber organization in PN0 lung. Asterisk indicates a neonatal AT2s localized in a cage-like elastin scaffold in the 3D view. Max projection: 20μm. Scale bar: 100μm.

**G.** Time-evolving spatial pattern of AT2s and elastin fibers on the edge of the left lung lobe during postnatal development. Max projections: 20μm. Scale bars: 100μm.

**H.** Quantification of % elastin fiber coverage/area. N = 3 mice per time point.

**I.** Schematic describing dynamic changes in AT2s and the elastin architecture during PN development.

**J.** Immunostaining for SFTPC and hydrazide in a healthy young human lung (15 years old) showing the spatial association of human AT2s and elastin fibers. Arrowheads indicate AT2s exhibiting no association with elastin fibers.

**K.** Immunostaining for COL4A1 and SFTPC in a healthy young human lung (15 years old). Max projections: 20μm. Scale bar: 50μm.

### Figure S3

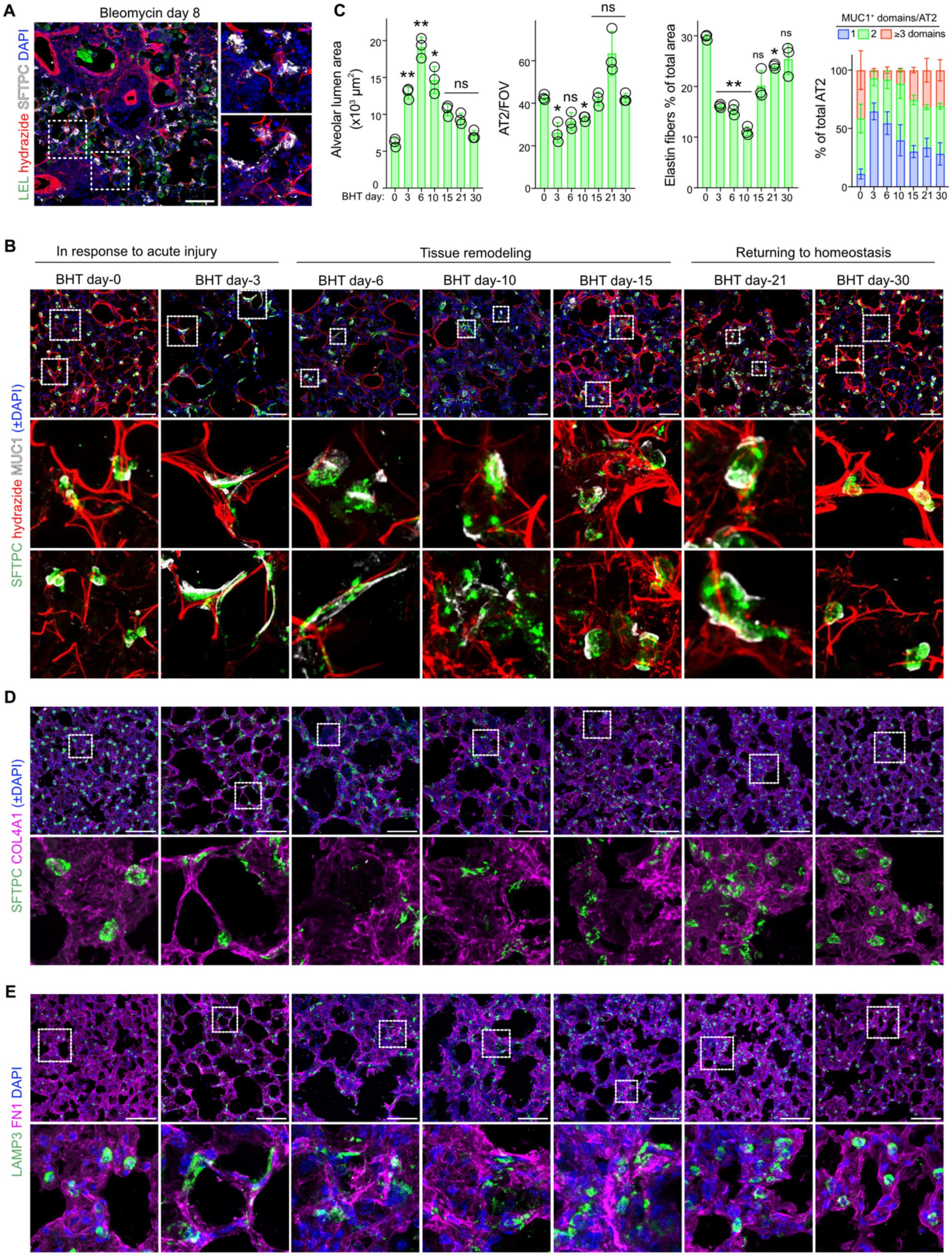

A
Bleomycin day 8
LEL hydrazide SFTPC DAPI
C
Alveolar lumen area (x10³ µm²)
0 5 10 15 20
** ** * ns
BHT day: 0 3 6 10 15 21 30
AT2/FOV
0 20 40 60
* ns * ns
0 3 6 10 15 21 30
Elastin fibers % of total area
0 10 20 30
** ns * ns
0 3 6 10 15 21 30
MUC1⁺ domains/AT2
1 2 ≥3 domains
% of total AT2
0 50 100
0 3 6 10 15 21 30
B
In response to acute injury
Tissue remodeling
Returning to homeostasis
BHT day-0
BHT day-3
BHT day-6
BHT day-10
BHT day-15
BHT day-21
BHT day-30
SFTPC hydrazide MUC1 (±DAPI)
D
SFTPC COL4A1 (±DAPI)
E
LAMP3 FN1 DAPI

**Fig. S3. Characterization of the BHT-injured lungs**

**A.** Immunostaining for SFTPC, LEL, and hydrazide in a bleomycin-injured region of the lung showing the disruption of the elastin fishnet-like architecture and altered AT2-elastin pattern. Scale bar: 100μm.

**B.** Immunostaining for SFTPC, MUC1 and hydrazide in BHT-injured lungs showing the dynamic change of tissue topology, AT2-elastin fiber organization patterns and AT2 cell shape. Max projections: 20μm. Scale bars: 100μm.

**C.** Quantitation of alveolar lumen area, AT2 cell number in a given area (424.26x424.26 $\mu m^2$), % of elastin fiber coverage/area and % of AT2s with different numbers of $MUC1^+$ domains. One-way ANOVA with the Geisser-Greenhouse correction followed by Dunnett’s multiple comparison test comparing each time point to day 0. $*P < 0.05$, $**P < 0.01$, ns, not significant, N = 3 mice.

**D and E.** Immunostaining for SFTPC and COL4A1 (D), and LAMP3 and FN1 (E) in BHT-injured lungs. Max projections: 20μm. Scale bars: 100μm.

Figure S4

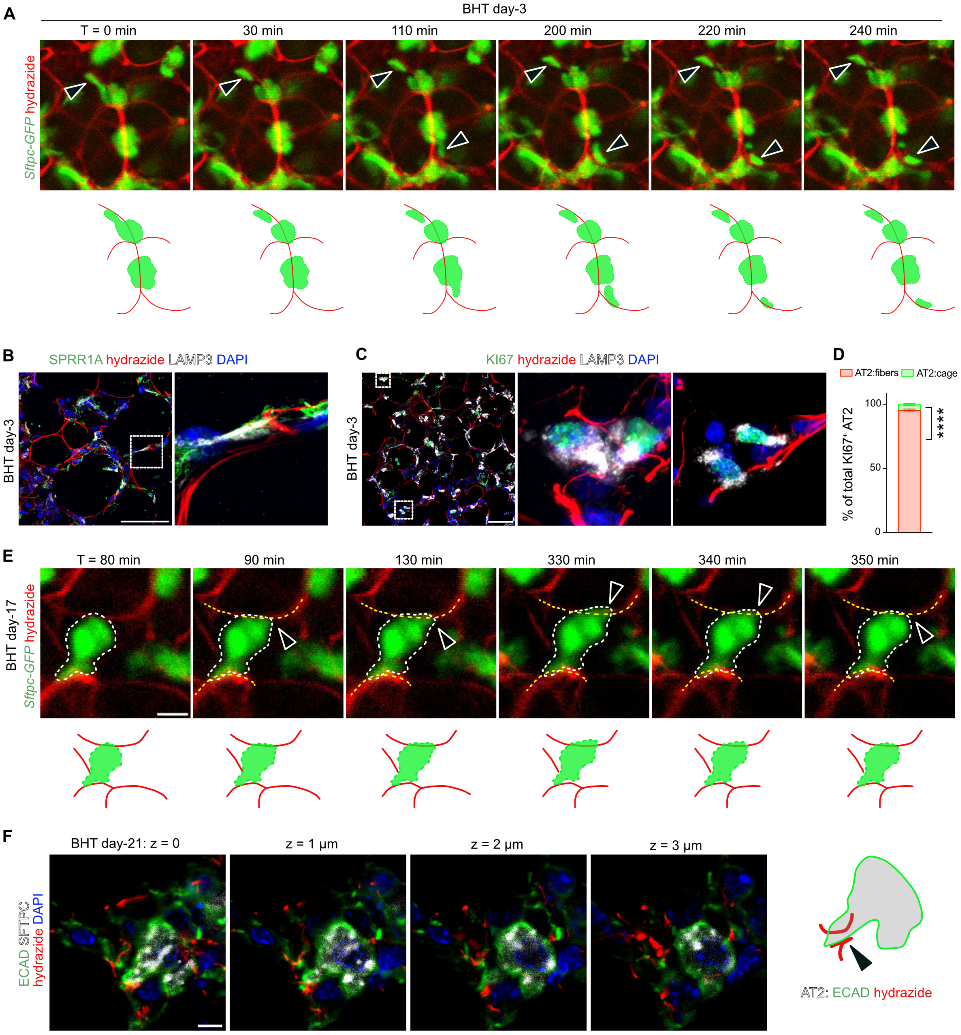



**Fig. S4. Live-imaging of dynamics of AT2s and elastin fibers in BHT-injured lungs.**

**A.** Live-imaging of BHT-injured day-3 lung shows AT2s morphological change and extend projecting structures (black arrowheads) along elastin fibers for migration. Scale bar: 10μm.

**B.** Immunostaining for LAMP3, SPRR1A and hydrazide in BHT-injured day-3 lung showing the elongated cell shape of a migrating AT2 cell. Max projections: 7μm. Scale bar: 50μm.

**C.** Immunostaining for LAMP3, KI67, and hydrazide on day-3 post BHT injury. Scale bar: 50μm.

**D.** Quantification of % proliferating AT2s showing the AT2:cage or AT2:fiber pattern in day-3 BHT-injured lungs. Paired Student’s *t* test, $****P < 0.0001$. N = 3 mice and n = 138 proliferating AT2s.

**E.** Live-imaging of BHT-injured day-17 lung shows that AT2s reside on elastin scaffolds and extend retractile projections (black arrowheads) towards neighboring elastin fibers. Scale bar: 10μm.

**F.** Immunostaining for SFTPC, ECAD (E-Cadherin) and hydrazide in a BHT-injured day-21 lung and schematic illustrating the proximity of E-cadhrin$^+$ cell projection and hydrazide-labeled elastin fibers. Scale bar: 5μm.

Figure S5

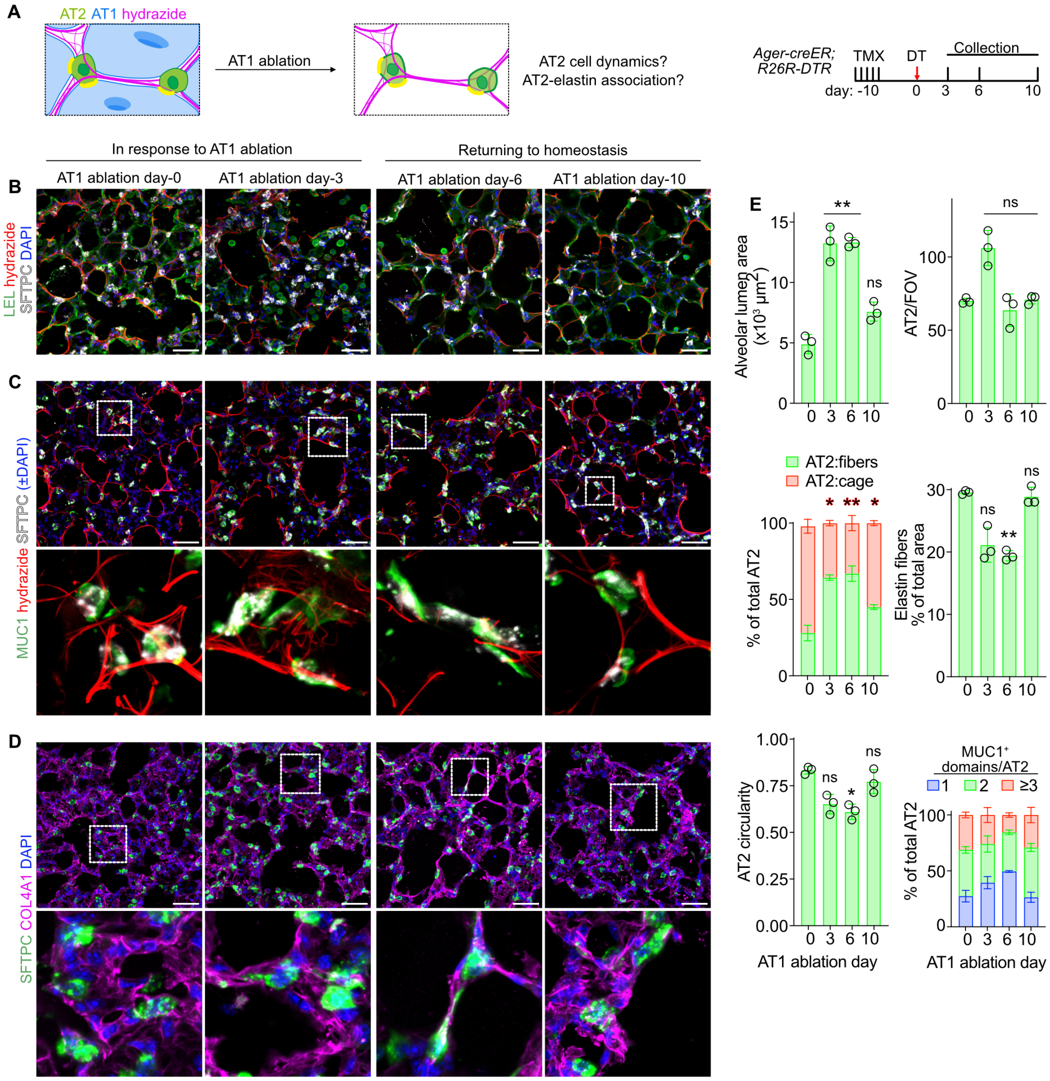


**Fig. S5. In the AT1 ablation model, the spatial pattern of AT2s and elastin fibers is disrupted and reestablished.**

**A.** Schematic illustrating the experimental hypothesis and workflow using the *Ager-creER;R26R-DTR* AT1 ablation model.

**B to D.** Immunostaining for SFTPC, LEL, and hydrazide (B), SFTPC, MUC1, and hydrazide (C), and SFTPC and COL4A1 (D) in AT1-ablated lungs. Max projections: 20μm. Scale bars: 50μm.

**E.** Quantification of alveolar lumen area, AT2 cell number in a given area (424.26x424.26 $\mu m^2$), % AT2s showing the AT2:cage or AT2:fiber pattern, % elastin fiber coverage/area, AT2 circularity, and % AT2s with different numbers of $MUC1^+$ domains per cell. One-way ANOVA with the Geisser-Greenhouse correction followed by Dunnett’s multiple comparison test comparing each time point to day 0. $*P < 0.05$, $**P < 0.01$, ns, not significant. N = 3 mice per time point.

Figure S6

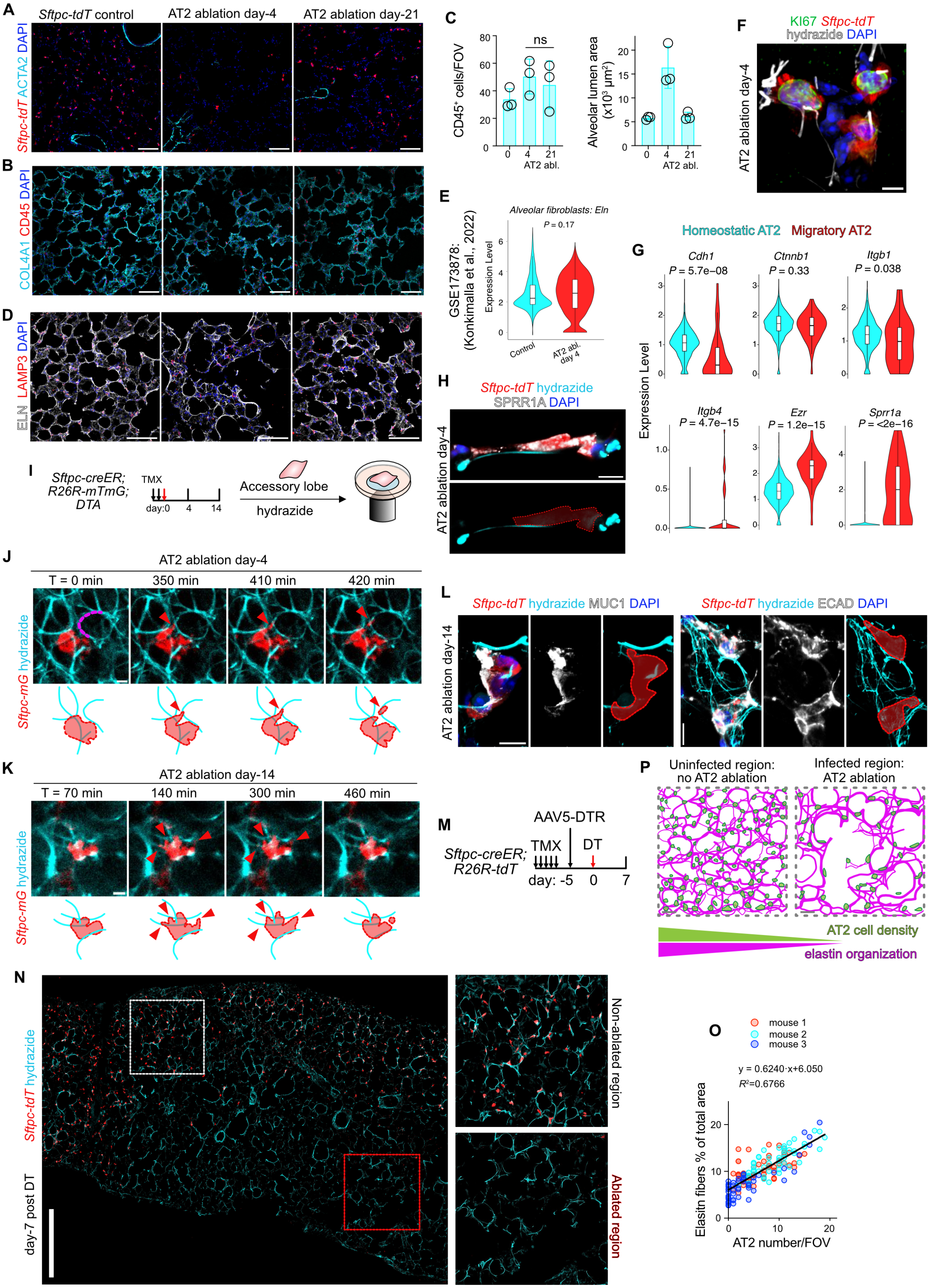

A
*Sftpc-tdT* control
AT2 ablation day-4
AT2 ablation day-21
*Sftpc-tdT* ACTA2 DAPI
B
COL4A1 CD45 DAPI
C
ns
CD45$^+$ cells/FOV
80
60
40
20
0
0 4 21
AT2 abl.
Alveolar lumen area (x$10^3$ μm$^2$)
20
15
10
5
0
0 4 21
AT2 abl.
D
ELN LAMP3 DAPI
E
GSE173878: (Konkimalla et al., 2022)
*Alveolar fibroblasts: Eln*
$P = 0.17$
Expression Level
6
4
2
0
Control
AT2 abl. day 4
F
KI67 *Sftpc-tdT* hydrazide DAPI
AT2 ablation day-4
G
Homeostatic AT2
Migratory AT2
Expression Level
*Cdh1*
$P$ = 5.7e−08
3
2
1
0
*Ctnnb1*
$P$ = 0.33
3
2
1
0
*Itgb1*
$P$ = 0.038
2
1
0
*Itgb4*
$P$ = 4.7e−15
1.0
0.5
0.0
*Ezr*
$P$ = 1.2e−15
3
2
1
0
*Sprr1a*
$P$ = <2e−16
4
2
0
H
*Sftpc-tdT* hydrazide SPRR1A DAPI
AT2 ablation day-4
I
*Sftpc-creER; R26R-mTmG; DTA*
TMX
day:0 4 14
Accessory lobe
hydrazide
J
AT2 ablation day-4
T = 0 min
350 min
410 min
420 min
*Sftpc-mG* hydrazide
K
AT2 ablation day-14
T = 70 min
140 min
300 min
460 min
*Sftpc-mG* hydrazide
L
*Sftpc-tdT* hydrazide MUC1 DAPI
*Sftpc-tdT* hydrazide ECAD DAPI
AT2 ablation day-14
M
*Sftpc-creER; R26R-tdT*
AAV5-DTR
TMX
DT
day: -5 0 7
N
*Sftpc-tdT* hydrazide
day-7 post DT
Non-ablated region
Ablated region
O
mouse 1
mouse 2
mouse 3
$y = 0.6240·x+6.050$
$R^2$=0.6766
Elasitn fibers % of total area
20
10
0
0 10 20
AT2 number/FOV
P
Uninfected region: no AT2 ablation
Infected region: AT2 ablation
AT2 cell density
elastin organization

**Fig. S6. Characterization of the AT2-ablated lungs.**

**A, B and D.** Immunostaining for ACTA2 (A), CD45 and COL4A1 (B), and LAMP3 and ELN (elastin) (D) in AT2-ablated lungs. Max projections: 10μm. Scale bars: 100μm.

**C.** Quantitation of $CD45^+$ cell number/field of view (FOV, 636.24x636.24 $μm^2$), and alveolar lumen area. N = 3 mice per time point. One-way ANOVA with the Geisser-Greenhouse correction followed by Dunnett’s multiple comparison test comparing each time point to day 0 was used to determine the significance of $CD45^+$ cell number/FOV.

**E.** Violin plot with box plot insert showing the expression of *Eln* in alveolar fibroblasts in the homeostatic lung and day-4 AT2-ablated lung (reanalyzed from GSE173878). Wilcoxon signed-rank test, $P = 0.17$ (not significant).

**F.** Immunostaining for KI67 and hydrazide in a day-4 AT2-ablated lung showing the spatial organization pattern of proliferating AT2s and elastin fibers. Scale bar: 5μm.

**G.** Violin plots with box plot inserts showing the expression of *Cdh1*, *Ctnnb1*, *Itgb1*, *Itgb4*, *Ezr* and *Sprr1a* in the homeostatic lung and day-4 AT2-ablated lung (reanalyzed from GSE173878). Wilcoxon signed-rank test, *P* values are as indicated in each panel.

**H.** Immunostaining for SPRR1A and hydrazide showing a migratory AT2 cell on day-4 following AT2 ablation. Scale bar: 5μm.

**I.** Experimental schematic of live-imaging on AT2-ablated lungs. *Sftpc-creER;R26R-mTmG;DTA* mice were administered with TMX followed by tissue collection at day-4 or 14, hydrazide staining and live-imaging.

**J.** Live-imaging of AT2-ablated day-4 lung shows that an AT2 cell extends a projecting structure (red arrowhead) along elastin fibers for migration. Scale bar: 10μm.

**K.** Live-imaging of AT2-ablated day-4 lung shows that an AT2 cell is residing on elastin scaffolds and extends retractile projections (red arrowheads) towards neighboring elastin fibers. Scale bar: 10μm.

**L.** Immunostaining for MUC1, E-Cadherin (ECAD) and hydrazide in day-14 AT2-ablated lungs.

**M.** Experimental schematic of AAV5-based regional AT2 ablation model. AAV5-DTR virus was intranasally administrated to TMX-induced *Sftpc-creER;R26R-tdT* mice at day-5 and diphtheria toxin was administered at day 0.

**N.** Hydrazide staining showing the regional ablation of AT2s in the *Sftpc-creER;R26R-tdT* lung, and the elastin organization in AT2-non-ablated and AT2-ablated regions. Scale bar: 500μm.

**O.** Scattered plots and regression analyses for % elastin fiber coverage/area and AT2 cell density (AT2 cell number/150x150 $μm^2$ area). A linear regression ($R^2 = 0.6766$) characterizes the correlation in the regional AT2 ablation model.

**P.** Schematic illustrating that regional ablation of AT2s correlates with elastin disorganization.

Figure S7

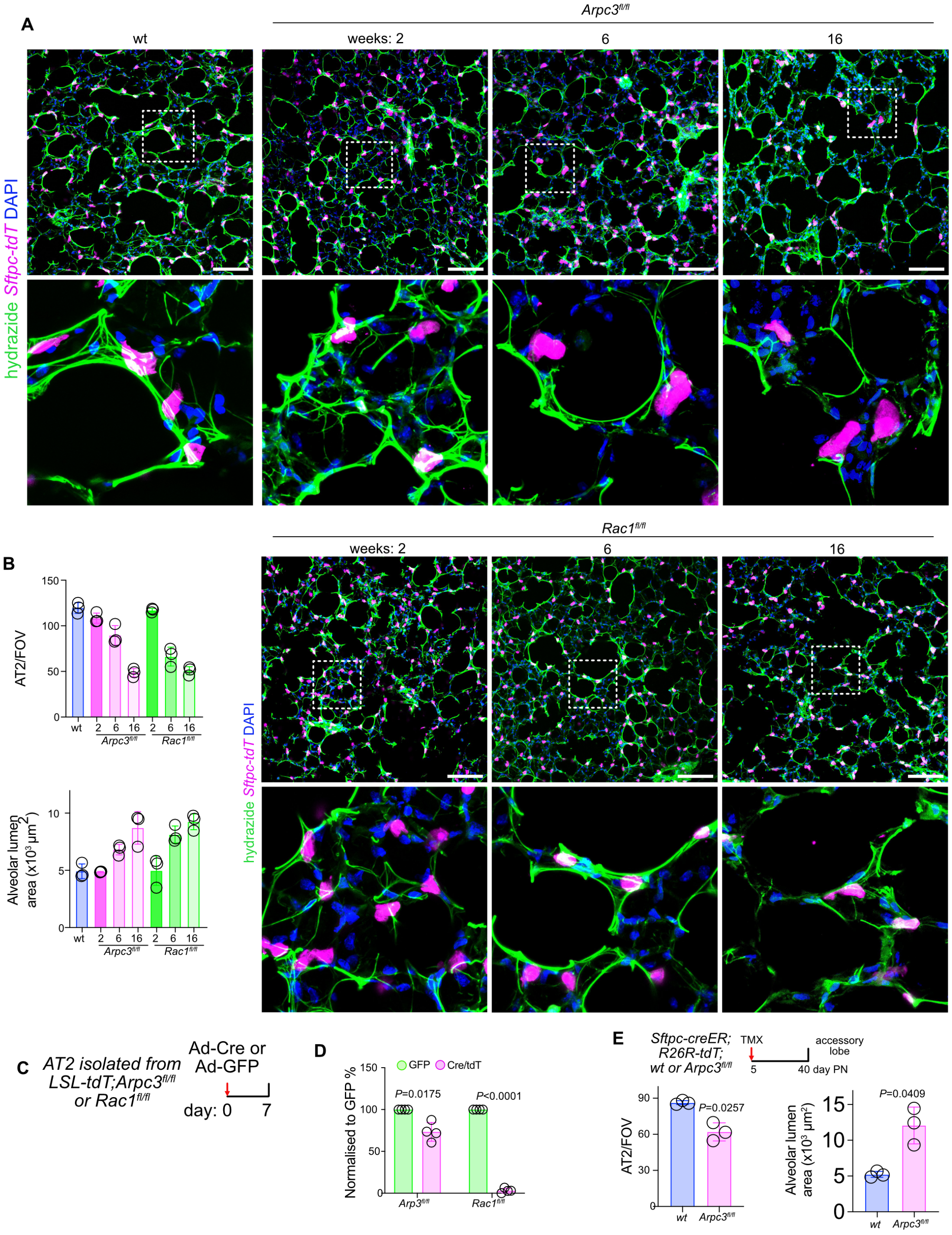


A
wt
$Arpc3^{fl/fl}$
weeks: 2
6
16
hydrazide *Sftpc-tdT* DAPI
$Rac1^{fl/fl}$
weeks: 2
6
16
hydrazide *Sftpc-tdT* DAPI
B
AT2/FOV
150
100
50
0
wt
2 6 16
$Arpc3^{fl/fl}$
2 6 16
$Rac1^{fl/fl}$
Alveolar lumen area (x$10^3$ $μm^2$)
10
5
0
wt
2 6 16
$Arpc3^{fl/fl}$
2 6 16
$Rac1^{fl/fl}$
C
*AT2 isolated from LSL-tdT;*$Arpc3^{fl/fl}$ *or* $Rac1^{fl/fl}$
Ad-Cre or Ad-GFP
day: 0 7
D
GFP
Cre/tdT
Normalised to GFP %
150
100
50
0
$P=0.0175$
$P<0.0001$
$Arp3^{fl/fl}$
$Rac1^{fl/fl}$
E
*Sftpc-creER; R26R-tdT; wt or* $Arpc3^{fl/fl}$
TMX
5
40 day PN
accessory lobe
AT2/FOV
90
60
30
0
$P=0.0257$
*wt*
$Arpc3^{fl/fl}$
Alveolar lumen area (x$10^3$ $μm^2$)
15
10
5
0
$P=0.0409$
*wt*
$Arpc3^{fl/fl}$

**Fig. S7. Characterization of the *Sftpc-creER;R26R-tdT;Arpc3*$^{fl/fl}$ *and Sftpc-creER;R26R-tdT;Rac1*$^{fl/fl}$ lungs.**

**A.** Hydrazide staining showing the AT2-elastin fiber organization pattern and the elastin architecture in control and AT2-specific *Arpc3-* or *Rac1*-depleted lungs. Max projections: 20μm. Scale bars: 100μm.

**B.** Quantification of AT2 cell number in a given area (636.24x636.24 $\mu m^2$) and alveolar lumen area. N = 3 mice per time point or condition.

**C.** Experimental schematic for AT2s isolation from *R26R-LSL-Arpc3*$^{fl/fl}$ *and Rac1*$^{fl/fl}$ mice and cultured on Collagen I followed by treatment with adenovirus-Cre or Adenovirus-GFP (control).

**D.** Quantification of cell number attached to the Collagen I culture of *Arpc3- or Rac1*-depleted cells as normalized to the controls. Paired Student’s *t* test, *P* values are as indicated in the panel.

**E.** Experimental schematic for *Arpc3* depletion in AT2s during postnatal development from PN5 to PN40. Quantification of AT2 cell number in a given area (636.24x636.24 $\mu m^2$) and alveolar lumen area. Two-tailed unpaired t-test with Welch’s correction, *P* values are as indicated in each panel. N = 3 mice per condition.

Figure S8

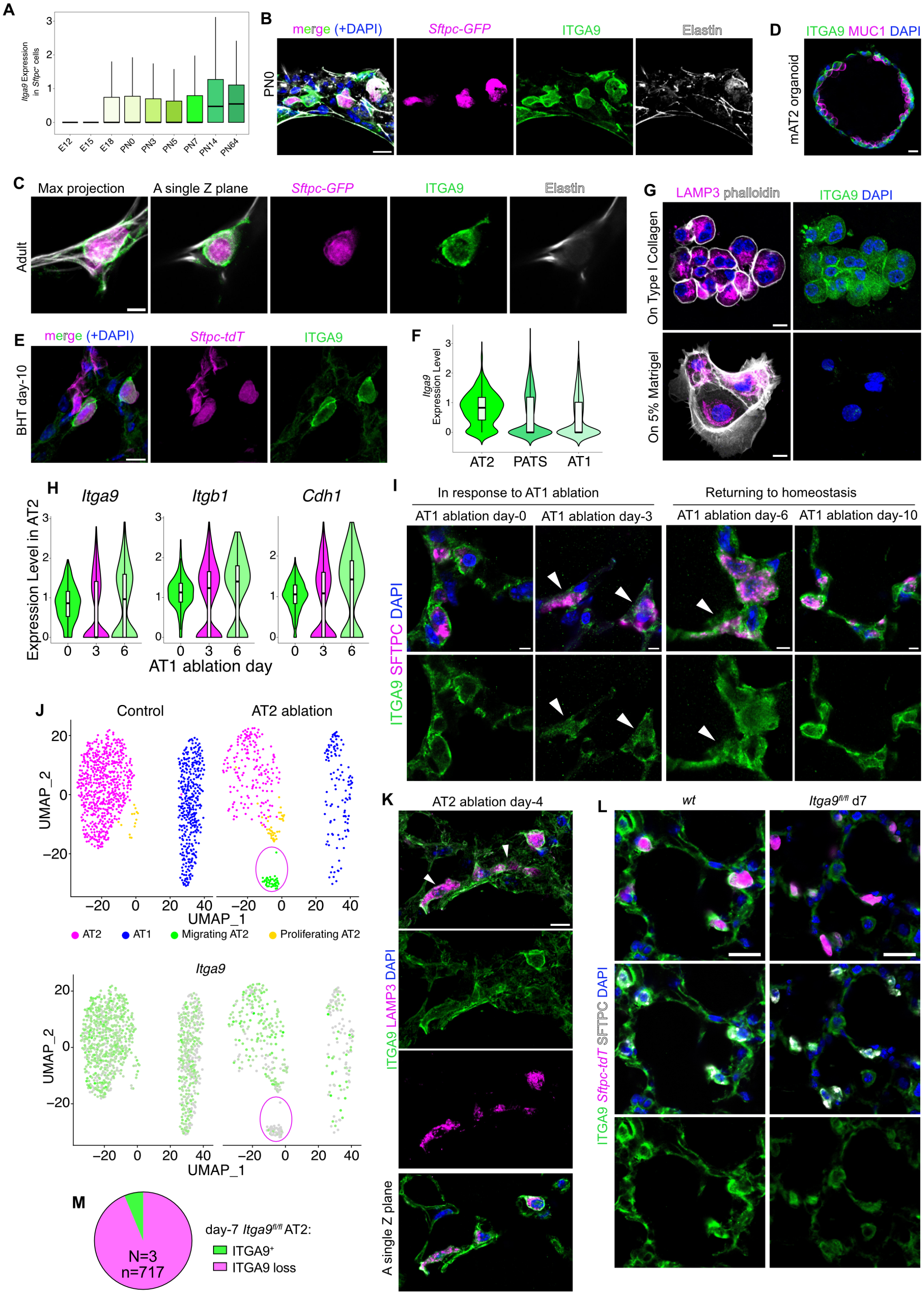


A
*Itga9* Expression in *Sftpc*$^+$ cells
3
2
1
0
E12
E15
E18
PN0
PN3
PN5
PN7
PN14
PN64
B
merge (+DAPI)
*Sftpc-GFP*
ITGA9
Elastin
PN0
D
ITGA9 MUC1 DAPI
mAT2 organoid
C
Max projection
A single Z plane
*Sftpc-GFP*
ITGA9
Elastin
Adult
G
LAMP3 phalloidin
ITGA9 DAPI
On Type I Collagen
On 5% Matrigel
E
merge (+DAPI)
*Sftpc-tdT*
ITGA9
BHT day-10
F
*Itga9* Expression Level
3
2
1
0
AT2
PATS
AT1
H
Expression Level in AT2
*Itga9*
3
2
1
0
0 3 6
*Itgb1*
3
2
1
0
0 3 6
*Cdh1*
2
1
0
0 3 6
AT1 ablation day
I
In response to AT1 ablation
Returning to homeostasis
AT1 ablation day-0
AT1 ablation day-3
AT1 ablation day-6
AT1 ablation day-10
ITGA9 SFTPC DAPI
J
Control
AT2 ablation
UMAP_2
20
0
−20
−20 0 20 40
−20 0 20 40
UMAP_1
AT2
AT1
Migrating AT2
Proliferating AT2
*Itga9*
UMAP_2
20
0
−20
−20 0 20 40
−20 0 20 40
UMAP_1
K
AT2 ablation day-4
ITGA9 LAMP3 DAPI
A single Z plane
L
*wt*
*Itga9*$^{fl/fl}$ d7
ITGA9 *Sftpc-tdT* SFTPC DAPI
M
N=3
n=717
day-7 *Itga9*$^{fl/fl}$ AT2:
ITGA9$^+$
ITGA9 loss

**Fig. S8. Characterization of ITGA9 expression in the lung and the *Sftpc-creER;R26R-tdT;Itga9*$^{fl/fl}$ lungs.**

**A.** Box plot showing the expression of *Itga9* in *Sftpc*$^{+}$ cells in developing mouse lungs (reanalyzed from GSE160876 and GSE165063).

**B and C.** Immunostaining for ITGA9 and ELN (elastin) in a PN0 lung (B, scale bar: 10μm) and an adult homeostatic lung (C, max projection: 20μm. Scale bar: 5μm).

**D.** Immunostaining for ITGA9 (basolateral) and MUC1 (apical) in an established mouse AT2 organoid. Scale bar: 20μm.

**E.** Immunostaining for ITGA9 in a day 10 BHT-injured S*ftpc-creER;R26R-tdT lung*. Scale bar: 10μm.

**F.** Violin plots with box plot inserts showing the expression of *Itga9* in AT2s, pre-alveolar type 1 transitional cell state (PATS) and AT1s (reanalyzed from GSE218665).

**G.** Immunostaining for ITGA9, LAMP3, and phalloidin in cultured AT2s. Scale bars: 10μm.

**H.** Violin plots with box plot inserts showing the expression of *Itga9*, *Itgb1,* and *Cdh1* in AT2s of day 0, 3, and 6 AT1-ablated lungs (reanalyzed from GSE218665).

**I.** Immunostaining for ITGA9 and SFTPC showing dynamic localization changes of ITGA9 in AT2s in the AT1 ablation model. Max projections: 10μm. Scale bars: 5μm.

**J.** UMAPs of alveolar epithelial cells in the AT2 ablation model and gene expression of *Itga9* (reanalyzed from GSE173878).

**K.** Immunostaining for ITGA9 and LAMP3 showing dynamic localization changes of ITGA9 in AT2s in the AT2 ablation model. Max projection: 10μm. Scale bars: 5μm

**L.** Immunostaining for ITGA9 showing efficient depletion in the *Sftpc-creER;R26R-tdT;Itga9*$^{fl/fl}$ model.

**M.** Quantitation of ITGA9 expression in *Itga9*-depleted AT2s. N = 3 mice.

Figure S9

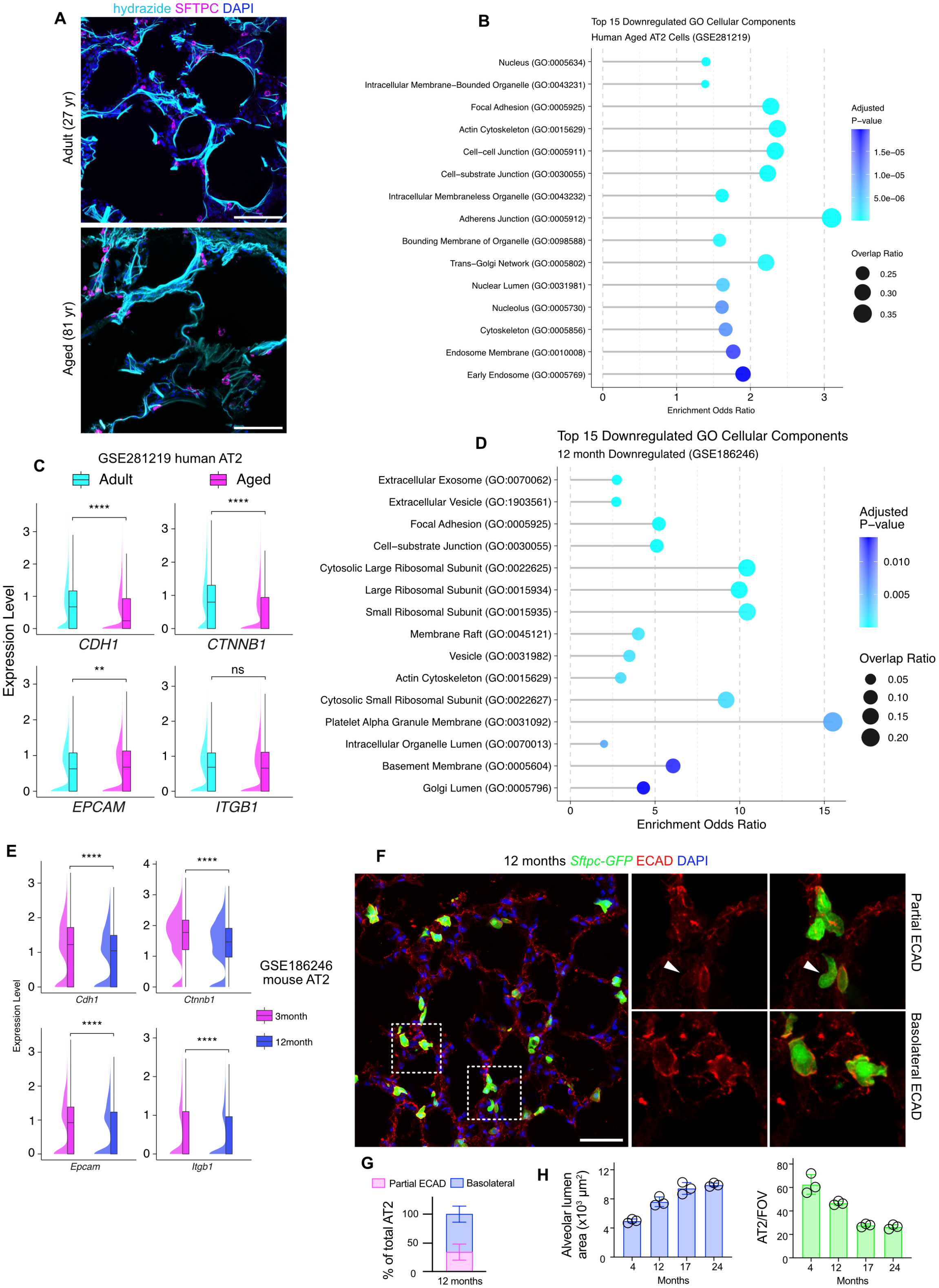

A
hydrazide SFTPC DAPI
Adult (27 yr)
Aged (81 yr)
B
Top 15 Downregulated GO Cellular Components
Human Aged AT2 Cells (GSE281219)
Nucleus (GO:0005634)
Intracellular Membrane−Bounded Organelle (GO:0043231)
Focal Adhesion (GO:0005925)
Actin Cytoskeleton (GO:0015629)
Cell−cell Junction (GO:0005911)
Cell−substrate Junction (GO:0030055)
Intracellular Membraneless Organelle (GO:0043232)
Adherens Junction (GO:0005912)
Bounding Membrane of Organelle (GO:0098588)
Trans−Golgi Network (GO:0005802)
Nuclear Lumen (GO:0031981)
Nucleolus (GO:0005730)
Cytoskeleton (GO:0005856)
Endosome Membrane (GO:0010008)
Early Endosome (GO:0005769)
0 1 2 3
Enrichment Odds Ratio
Adjusted P−value
1.5e−05
1.0e−05
5.0e−06
Overlap Ratio
0.25
0.30
0.35
C
GSE281219 human AT2
Adult
Aged
Expression Level
****
3 2 1 0
CDH1
****
3 2 1 0
CTNNB1
**
3 2 1 0
EPCAM
ns
3 2 1 0
ITGB1
D
Top 15 Downregulated GO Cellular Components
12 month Downregulated (GSE186246)
Extracellular Exosome (GO:0070062)
Extracellular Vesicle (GO:1903561)
Focal Adhesion (GO:0005925)
Cell−substrate Junction (GO:0030055)
Cytosolic Large Ribosomal Subunit (GO:0022625)
Large Ribosomal Subunit (GO:0015934)
Small Ribosomal Subunit (GO:0015935)
Membrane Raft (GO:0045121)
Vesicle (GO:0031982)
Actin Cytoskeleton (GO:0015629)
Cytosolic Small Ribosomal Subunit (GO:0022627)
Platelet Alpha Granule Membrane (GO:0031092)
Intracellular Organelle Lumen (GO:0070013)
Basement Membrane (GO:0005604)
Golgi Lumen (GO:0005796)
0 5 10 15
Enrichment Odds Ratio
Adjusted P−value
0.010
0.005
Overlap Ratio
0.05
0.10
0.15
0.20
E
Expression Level
****
3 2 1 0
Cdh1
****
4 3 2 1 0
Ctnnb1
****
3 2 1 0
Epcam
****
3 2 1 0
Itgb1
GSE186246 mouse AT2
3month
12month
F
12 months Sftpc-GFP ECAD DAPI
Partial ECAD
Basolateral ECAD
G
Partial ECAD
Basolateral
% of total AT2
100 50 0
12 months
H
Alveolar lumen area (x$10^3$ $μm^2$)
12 8 4 0
4 12 17 24
Months
AT2/FOV
80 60 40 20 0
4 12 17 24
Months

**Fig. S9. Characterization of AT2s and elastin fibers in the aged lungs.**

**A.** Immunostaining for SFTPC and hydrazide in human adult and aged lungs. Max projections: 20μm. Scale bars: 100μm.

**B.** Pathway enrichment analysis showing the top 15 downregulated GO cellular components in aged human AT2s (reanalyzed from GSE281219).

**C.** Violin plot with box plot inserts showing the expression of *CDH1*, *CTNNB1*, *EPCAM,* and *ITGB1* in adult and aged human AT2s. Wilcoxon signed-rank test, $p$ values are as indicated in each panel.

**D.** Pathway enrichment analysis showing the top 15 downregulated GO cellular components in 12 months mouse AT2s (reanalyzed from GSE186246).

**E.** Violin plot with box plot inserts showing the expression of *Cdh1*, *Ctnnb1*, *Epcam,* and *Itgb1* in adult and aged human AT2s. Wilcoxon signed-rank test, $p$ values are as indicated in each panel.

**F.** Immunostaining for E-Cadherin (ECAD) in a 12 month old mouse lung showing the loss of basolateral E-Cadherin localization and expression (white arrowheads) as aging.

**G.** Quantification of ECAD localization and expression in 12-month-old mouse AT2s.

**H.** Quantification of alveolar lumen area and AT2 cell number in a given area (424.26x424.26 $μm^2$). N = 3 mice per time point.

### Figure S10

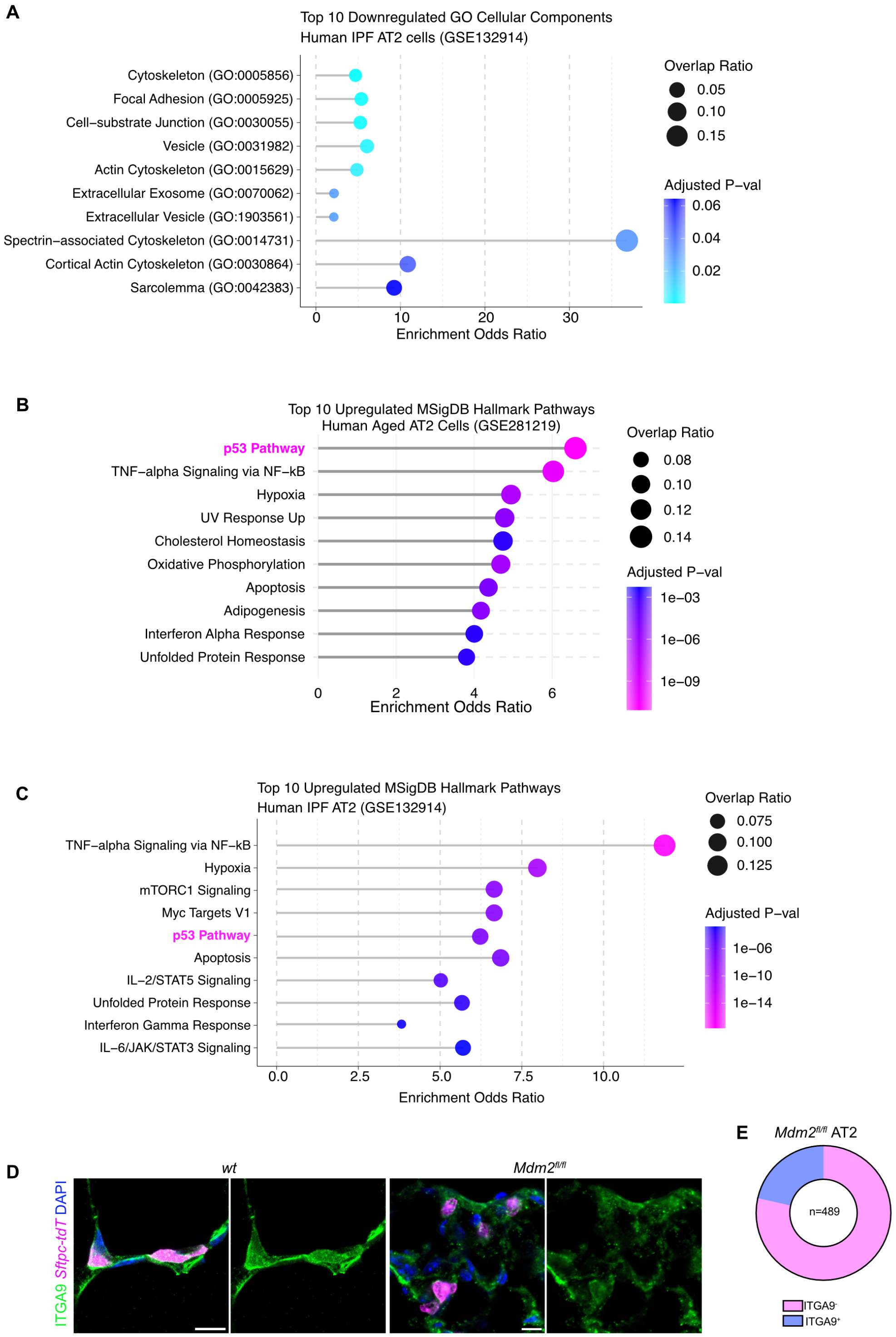


A
Top 10 Downregulated GO Cellular Components
Human IPF AT2 cells (GSE132914)
Cytoskeleton (GO:0005856)
Focal Adhesion (GO:0005925)
Cell−substrate Junction (GO:0030055)
Vesicle (GO:0031982)
Actin Cytoskeleton (GO:0015629)
Extracellular Exosome (GO:0070062)
Extracellular Vesicle (GO:1903561)
Spectrin−associated Cytoskeleton (GO:0014731)
Cortical Actin Cytoskeleton (GO:0030864)
Sarcolemma (GO:0042383)
0 10 20 30
Enrichment Odds Ratio
Overlap Ratio
0.05
0.10
0.15
Adjusted P−val
0.06
0.04
0.02
B
Top 10 Upregulated MSigDB Hallmark Pathways
Human Aged AT2 Cells (GSE281219)
**p53 Pathway**
TNF−alpha Signaling via NF−kB
Hypoxia
UV Response Up
Cholesterol Homeostasis
Oxidative Phosphorylation
Apoptosis
Adipogenesis
Interferon Alpha Response
Unfolded Protein Response
0 2 4 6
Enrichment Odds Ratio
Overlap Ratio
0.08
0.10
0.12
0.14
Adjusted P−val
1e−03
1e−06
1e−09
C
Top 10 Upregulated MSigDB Hallmark Pathways
Human IPF AT2 (GSE132914)
TNF−alpha Signaling via NF−kB
Hypoxia
mTORC1 Signaling
Myc Targets V1
**p53 Pathway**
Apoptosis
IL−2/STAT5 Signaling
Unfolded Protein Response
Interferon Gamma Response
IL−6/JAK/STAT3 Signaling
0.0 2.5 5.0 7.5 10.0
Enrichment Odds Ratio
Overlap Ratio
0.075
0.100
0.125
Adjusted P−val
1e−06
1e−10
1e−14
D
ITGA9 *Sftpc-tdT* DAPI
*wt*
$Mdm2^{fl/fl}$
E
$Mdm2^{fl/fl}$ AT2
n=489
$ITGA9^{-}$
$ITGA9^{+}$

**Fig. S10. Reanalysis of IPF and aged human AT2s; characterization of *Mdm2*-depleted mouse AT2s.**

**A.** Pathway enrichment analysis showing the top 10 downregulated GO cellular components in human IPF AT2s (reanalyzed from GSE132914).

**B.** Pathway enrichment analysis showing the top 10 upregulated MSigDB hallmark pathways in aged human AT2s (reanalyzed from GSE281219).

**C.** Pathway enrichment analysis showing the top 10 upregulated MSigDB hallmark pathways in aged human AT2s (reanalyzed from GSE132914).

**D.** Immunostaining for ITGA9 showing the loss of ITGA9 in some *Mdm2*-depleted AT2s. Max projections: 20μm. Scale bars: 10μm.

**E.** Quantification of ITGA9 expression in AT2-specific *Mdm2*-depleted lungs. N = 3 mice.

Figure S11

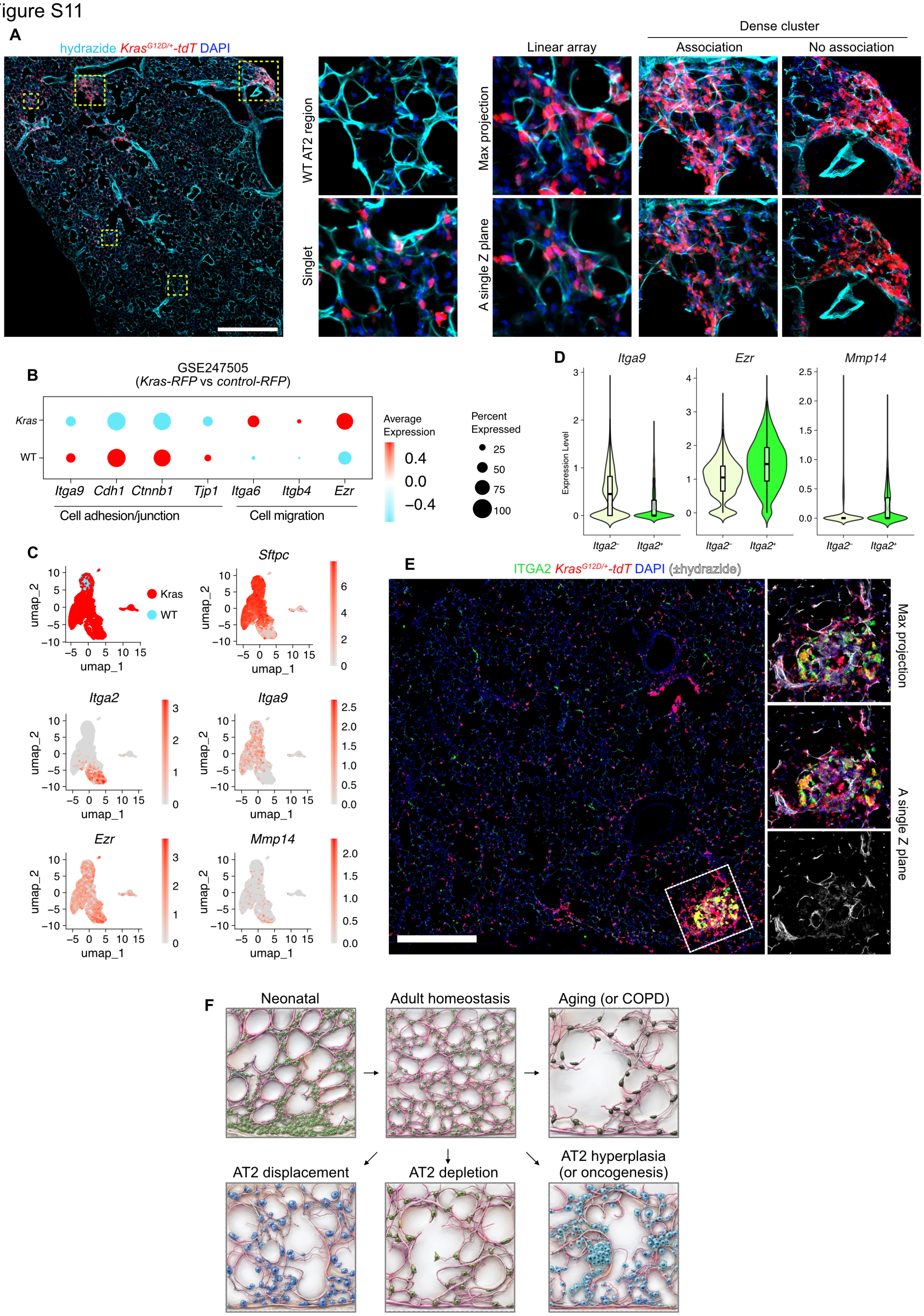


A
hydrazide $Kras^{G12D/+}$-tdT DAPI
WT AT2 region
Singlet
Max projection
A single Z plane
Linear array
Dense cluster
Association
No association
B
GSE247505
(Kras-RFP vs control-RFP)
Kras
WT
Itga9 Cdh1 Ctnnb1 Tjp1 Itga6 Itgb4 Ezr
Cell adhesion/junction
Cell migration
Average Expression
0.4
0.0
−0.4
Percent Expressed
25
50
75
100
C
Kras
WT
umap_2
10 5 0 −5 −10
umap_1
−5 0 5 10 15
Sftpc
umap_2
10 5 0 −5 −10
umap_1
−5 0 5 10 15
6 4 2 0
Itga2
umap_2
10 5 0 −5 −10
umap_1
−5 0 5 10 15
3 2 1 0
Itga9
umap_2
10 5 0 −5 −10
umap_1
−5 0 5 10 15
2.5 2.0 1.5 1.0 0.5 0.0
Ezr
umap_2
10 5 0 −5 −10
umap_1
−5 0 5 10 15
3 2 1 0
Mmp14
umap_2
10 5 0 −5 −10
umap_1
−5 0 5 10 15
2.0 1.5 1.0 0.5 0.0
D
Expression Level
Itga9
3 2 1 0
$Itga2^-$ $Itga2^+$
Ezr
4 3 2 1 0
$Itga2^-$ $Itga2^+$
Mmp14
2.5 2.0 1.5 1.0 0.5 0.0
$Itga2^-$ $Itga2^+$
E
ITGA2 $Kras^{G12D/+}$-tdT DAPI (±hydrazide)
Max projection
A single Z plane
F
Neonatal
Adult homeostasis
Aging (or COPD)
AT2 displacement
AT2 depletion
AT2 hyperplasia (or oncogenesis)


.

**Fig. S11. Characterization of AT2s and elastin fibers in the AT2-specific $Kras^{G12D}$-activated lungs.**

**A.** Hydrazide staining showing the spatial heterogeneity in the organization of $Kras^{G12D}$-activated cells and elastin fibers. Max projections: 20μm. Scale bar: 500μm.

**B.** Dot plot showing the expression of genes of interest in control and $Kras^{G12D}$-activated AT2s (reanalyzed from GSE247505).

**C.** UMAPs of control and $Kras^{G12D}$-activated AT2s showing the expression of genes of interest (reanalyzed from GSE247505).

**D.** Violin plots and box plot inserts showing the expression of *Itga9*, *Ezr* and *Mmp14* in $Itga2^{+}$ and $Itga2^{-}$ $Kras^{G12D}$-activated AT2s.

**E.** Immunostaining for ITGA2 and hydrazide showing the distorted elastin organization around the $ITGA2^{+}$ clone and the loss of association between $Kras^{G12D}$-activated AT2s and elastin fibers.

**F.** Schematic illustrating that AT2-elastin organization is gradually established during postnatal development, and disrupted with age and in lung disease such as COPD. Both AT2 depletion and hyperplasia lead to disorganization of elastin networks. AT2 displacement due to perturbations in cell attachment affects the elastin architecture. Illustration was first generated using Affinity and was edited using Illustrae.co.

**Movie S1.**

Wholemount imaging of an adult *Sftpc-GFP* mouse lung stained with hydrazide showing AT2s are localized in a cage-like scaffold of elastin fibers (white arrow heads, AT2:cage) or associated with elastin fibers that do not organize into a 3D scaffold (AT2:fibers). Corresponding to Figure 1C.

**Movie S2.**

Live-imaging of AT2s on BHT day-3 injured lung shows that AT2s change their cuboidal shape and extend projecting structures along elastin fibers for migration. Corresponding to Figure 2E.

**Movie S3.**

Live-imaging of AT2s in day-17 BHT-injured lungs shows that AT2s are residing on elastin scaffolds and extend retractile projections towards neighboring elastin fibers. Corresponding to Figure 2F.

**Movie S4.**

Wholemount imaging of control and AT2-ablated lungs stained with hydrazide showing the significant loss of AT2s and simplified elastin architecture after AT2 ablation. Corresponding to Figure 3D.
